# Mapping uncharted metabolism through untargeted metabolite–protein covariation

**DOI:** 10.64898/2026.12.11.773308

**Authors:** Bingsen Zhang, Erik K. Henze, Stephanus Yang, Nicholas F. Polizzi, Edward T. Chouchani

## Abstract

Cellular metabolism encompasses a vast diversity of metabolites, yet the origins, fates, and functions of many remain unknown. Here, we develop UnCLAMP, which applies machine learning to untargeted metabolomics and proteomics to nominate functional relationships from natural abundance covariation without requiring prior metabolite identification. This approach enables systematic prediction of biochemical reactions and protein regulators associated with 2,641 metabolite mass features, providing a vehicle for functional annotation of the uncharted metabolome. Across liver and brown adipose tissue from outbred mice, UnCLAMP nominates 37,953 protein–feature associations for thousands of metabolite features. UnCLAMP integrates *in silico* protein–metabolite co-folding to provide a structural basis for nominating unindexed metabolic reactions across a diverse range of orphan metabolic processes. Exemplifying this approach, we discover mouse Ces2h and human CES2 as di- and mono-carboxylic acylcarnitine hydrolases, revealing a previously unknown role for these enzymes in acylcarnitine metabolism. An interactive resource enables exploration of thousands of metabolites and candidate regulators: https://chouchanilab.com/UnCLAMP. By allowing protein relationships to guide chemical and functional annotation, UnCLAMP establishes a scalable framework for charting mammalian metabolism.

---

Mass spectrometry detects thousands of small-molecule features in biological samples, yet much of this chemical diversity remains both undefined in terms of chemical structure, and disconnected from known metabolic pathways^1,2^. Spectral prediction, chemical language models and synthesized reference libraries are expanding access to this metabolic ‘dark matter’^1,3–5^. Chemical identity alone, however, does not establish how a metabolite is produced, consumed, or regulated. Conversely, many documented enzymatic activities remain unassigned to a protein sequence^6,7^. Connecting uncharacterized molecules to the proteins that govern their abundance is therefore a central challenge in mapping metabolism.

We recently developed metabolite–protein covariation architecture (MPCA), which combines mass spectrometry with machine learning to nominate functional relationships from abundance variation across genetically diverse individuals^8^. Applied to liver and brown adipose tissue from 163 Diversity Outbred^9,10^ mice, MPCA recapitulated enzyme–metabolite, transporter, and pathway relationships, and nominated previously undescribed ones, allowing for the discovery of a protein that controls cysteine catabolism^8^. However, this analysis was restricted to 285 metabolites identified against chemical standards, excluding the unannotated features that comprise the majority of metabolomics data.

Here we develop UnCLAMP, Untargeted Covariation-based Learning of Associations between Metabolites and Proteins, which extends the principle of covariation analysis to the entire untargeted metabolite *m*/*z* (metabolite mass-to-charge ratio) space, without requiring prior chemical identification. Integrating metabolite features with parallel proteomic analysis spanning 11,868 proteins yields 37,953 protein–feature associations, over an order of magnitude improvement over MPCA. We further developed a deconvolution and prioritization framework, combined with systematic structural curation of protein-metabolite association pairs, structurally nominating 44 unindexed enzyme–metabolite activities, across diverse classes including transferases, hydrolases, oxidoreductases, and transporters. By placing unidentified features in protein-anchored biological contexts, UnCLAMP provides a basis for systematic nomination of metabolite classes, their regulators, and their position in cellular metabolism.

In one demonstration of the discovery potential of UnCLAMP we focus our attention on mono- and di-carboxylic acylcarnitines, clinically important metabolites^11–14^ whose turnover remains incompletely defined. UnCLAMP identifies mouse carboxylesterase Ces2h as the first known dicarboxylic acylcarnitine hydrolase, assigning a key missing reaction in this pathway. Comparative functional analysis reveals distinct substrate specialization in human CES2, which preferentially hydrolyzes medium-chain monocarboxylic acylcarnitines. These findings identify a previously unrecognized endogenous substrate class for a major drug-metabolizing enzyme implicated in lipid homeostasis and metabolic disease^15–17^. Together, these discoveries establish UnCLAMP as a framework for connecting unassigned metabolomic signals to enzymes and reactions that govern cellular metabolism.

## RESULTS

### UnCLAMP: annotating the uncharted metabolome using protein covariation

To investigate protein-metabolite functional relationships at scale, we built UnCLAMP using paired untargeted metabolomic and proteomic data from 163 female Diversity Outbred mice. The proteomic data spans 11,868 proteins across brown adipose tissue (BAT) and liver. Compared to MPCA^8^, which limited covariation to 285 metabolites, UnCLAMP analyte coverage increased approximately 11- to 14-fold to 3,082 mass features in BAT and 3,918 in liver. Within each tissue, we used a least absolute shrinkage and selection operator (LASSO) regression framework to identify subsets of proteins whose abundances collectively predicted each untargeted and quantifiable metabolite mass feature, defined by its *m/z* and retention time **(Figure 1A)**^18,19^. The number of analytes with at least one protein predictor increased from 131 to 1,454 in BAT and from 110 to 1,187 in liver. Protein–feature associations increased approximately tenfold to 18,263 and 19,690, respectively, yielding 37,953 associations across both tissues **(Figure 1B; Table S1)**. Moreover, the number of proteins correlating with at least one metabolite feature increased from 914 to 3,263 in BAT and from 957 to 3,575 in liver **(Figure 1B)**.

**Figure 1.**
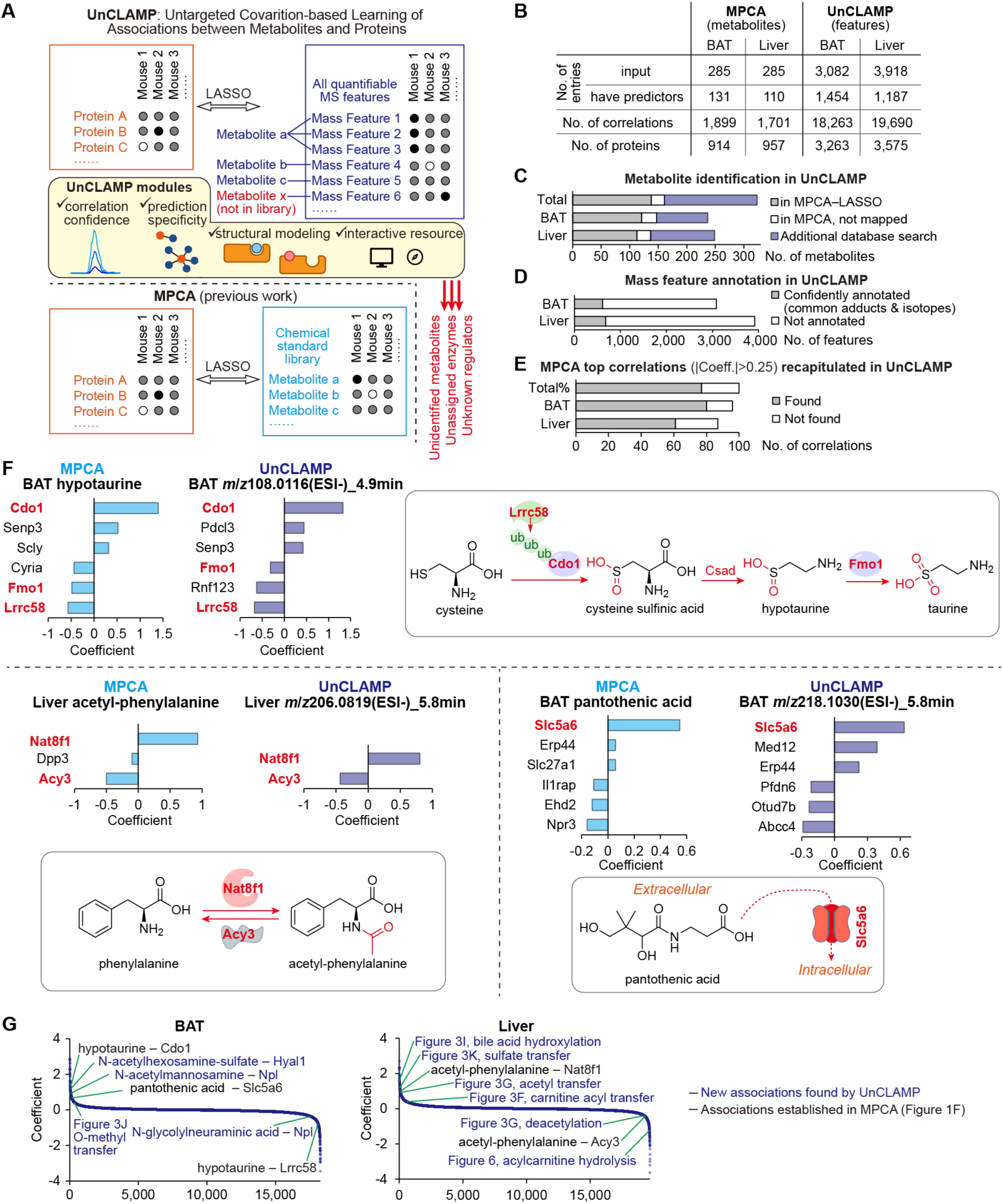
UnCLAMP: metabolite–protein covariation across the untargeted metabolome. **(A)** Study design: from a chemical standard-based metabolite panel (MPCA) to the untargeted metabolite mass feature space (UnCLAMP). A metabolite mass feature is defined by its *m*/*z* and retention time. UnCLAMP yields substantially broader metabolite coverage as well as correlation confidence and predictor specificity as additional outputs. **(B)** Scale of the UnCLAMP resource relative to MPCA. UnCLAMP increases analyte coverage ∼11–14-fold and yields ∼10-fold more correlations involving ∼3.6–3.7-fold more proteins than MPCA in each tissue. **(C)** Metabolites identified in UnCLAMP by mapping the MPCA panel or by additional database searches and manual curation; unmatched MPCA metabolites are also shown. **(D)** Extent of annotation for UnCLAMP metabolite mass features, including co-eluting adducts and isotopologues of identified metabolites. **(E)** Recapitulation of high-confidence MPCA correlations (|coefficient|>0.25) in UnCLAMP, restricted to MPCA metabolites mapped in UnCLAMP **(C)**. **(F)** LASSO coefficients for hypotaurine, acetyl-phenylalanine, and pantothenic acid with their top protein predictors in MPCA and UnCLAMP. Bars show the top 3 positive and negative predictors (except for acetyl-phenylalanine showing all predictors). Schematics indicate known biochemical relationships. **(G)** Landscape of UnCLAMP correlations. Waterfall plots of all correlation coefficients, BAT (n=18,263) and liver (n=19,690), with known relationships from **(F)** and new relationships from Figure 3 indicated. See also **Tables S1, S2**.

We next systematically annotated the chemical diversity in UnCLAMP using data from MS1 and data-dependent MS2 acquisitions. Related ion signals were grouped, molecular formulas were predicted with isotope support, and candidate annotations were retrieved from spectral and formula databases (mzCloud, Mass List including HMDB 5.0^20^, and ChemSpider). Matching these results to the 7,000 mass features used for LASSO modeling yielded 2,266 compound groups across BAT and liver, defined by unique molecular formula and retention time after consolidating ionization modes and requiring isotope pattern support **(Table S2)**. Of these, 785 compound groups had molecular formulas matching HMDB 5.0 entries **(Table S2)**. To provide additional reference points for interpreting uncharacterized features and benchmarking protein predictors against established metabolic relationships, we further manually curated the compound list based on standard-matched retention times, MS2 spectra, and molecular formula evidence with plausible metabolite assignments. These efforts further annotated 300 metabolites, primarily representing well-detected mass features **(Figure 1C; Table S2**. Accounting for 15 common isotope and adduct forms (see **Methods**) expanded the coverage of these 300 curated metabolites to 1,293 mass features, representing 18.5% of all UnCLAMP input features **(Figure 1D)**.

We asked whether this analysis recovered established biochemical relationships captured previously by MPCA. Among metabolites recovered in both analyses, UnCLAMP recapitulated 77% of the strongest previous associations **(Figure 1E)**. To further examine concordance between MPCA and UnCLAMP, we compared three cases representing mechanistically distinct modes of metabolite control previously found in MPCA **(Figures 1F and 1G)**. For example, the hypotaurine feature retained cysteine dioxygenase Cdo1, flavin-containing monooxygenase Fmo1, and a substrate-adaptor subunit of a Cullin-RING ubiquitin ligase Lrrc58 as leading predictors, recovering enzymes involved in its production and consumption together with a regulator of Cdo1 stability^8,21,22^. For N-acetylphenylalanine, both analyses identified Nat8f1 as the strongest positive predictor and Acy3 as the strongest negative predictor; these enzymes function as the acetyltransferase^23^ and aminoacylase^24^, respectively, catalyzing the forward and reverse reactions of a reversible acylation cycle. The analysis also preserved the pantothenic acid transporter Slc5a6 as the top predictor of this metabolite^25^. Thus, the expanded analysis using metabolite mass features retained established biology without requiring chemical identities as model inputs.

### Related ion signals strengthen biological predictions

A single metabolite can generate multiple mass features, including isotopologues, adducts, and in-source fragments. We asked whether modeling these signals separately could provide convergent evidence for a protein–metabolite association. To test this directly, we examined ion families from four metabolites – hypotaurine, pantothenic acid, betaine, and glycerophosphorylethanolamine – by plotting the abundance of each ion-family member and its leading correlated proteins against that of the anchor metabolite mass feature (i.e., major monoisotopic adduct). In every case, the annotated isotopologs, adducts, and in-source fragments of the parent metabolite, appearing within a narrow retention time window, closely tracked the anchor feature along the diagonal **(Figure 2A)**. More importantly, independently modelling these features recovered concordant leading protein predictors **(Figure 2A)**. Agreement across related ions therefore provided an internal measure of support for a protein–metabolite association.

**Figure 2.**
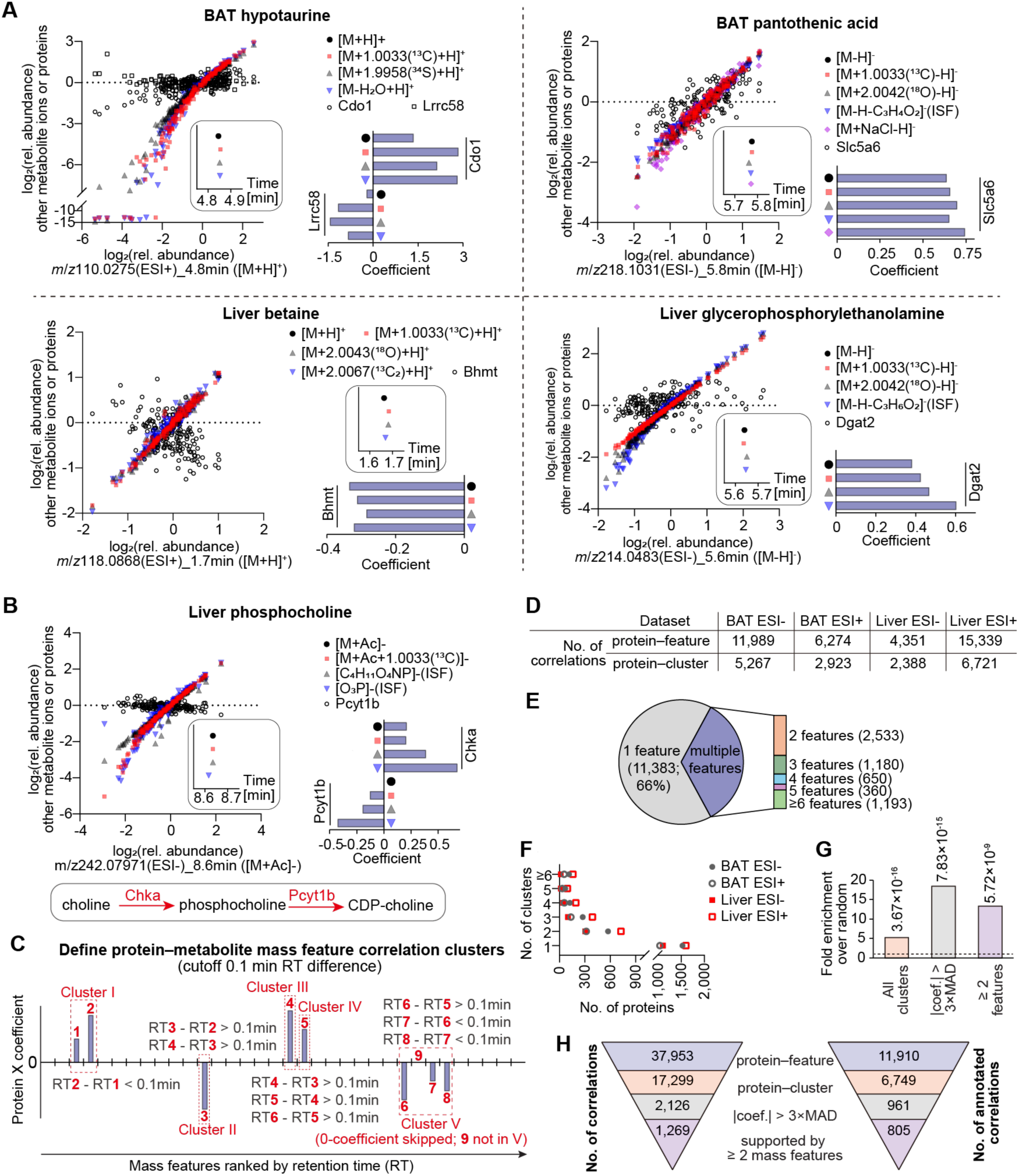
Ion-family concordance and cluster-level metabolite–protein correlations. **(A)** Relative abundances of anchor metabolite ions ([M+H]⁺ or [M–H]⁻) and their co-eluting isotopologues, adducts, or in-source fragments across Diversity Outbred mice for hypotaurine, pantothenate, betaine, and glycerophosphorylethanolamine. Bar charts show top protein predictors obtained by separately modeling each ion. ISF, in-source fragment. Number of animals, n=163. **(B)** Minor ions of phosphocholine recover Pcyt1b as a negative predictor, in addition to Chka. Ion abundance and independently fitted coefficients are shown as in **(A)**. Number of animals, n=163. **(C)** Schematic illustration for collapsing protein-correlated redundant mass features into clusters. For a given protein, features are ranked by retention time, and consecutive features whose retention times differ by ≤0.1 min are merged into one cluster. **(D)** Number of protein–feature associations before and after retention-time clustering. **(E)** Distribution of the number of metabolite mass features per protein-associated cluster. **(F)** Distribution of the number of associated clusters per protein. **(G)** Enrichment of UnCLAMP associations for curated direct protein–metabolite interactions. Bars indicate fold enrichment relative to a metabolite-matched random quantified-protein background for all cluster-level correlations, correlations passing the median absolute deviation (MAD)-based coefficient threshold (>0.257 or <-0.255), and correlations additionally supported by at least two mass features. One-sided exact *P* values were calculated by convolution of metabolite-specific hypergeometric distributions. The dashed horizontal line indicates the null expectation. **(H)** Filtering funnel of all protein–feature associations (left) and those containing annotated metabolites (right) into protein–cluster associations, coefficient outliers, and multi-feature-supported associations. Filters are as in **(C)** and **(G)**. See also **Table S3**.

Related ions could also reveal relationships missed by the dominant signal. For phosphocholine, the dominant acetate-adduct feature nominated Chka, which produces phosphocholine, but did not recover Pcyt1b among its leading predictors. Analysis of a minor isotopic feature and two in-source fragments additionally nominated Pcyt1b as a negative predictor, consistent with its role in consuming phosphocholine to produce CDP-choline **(Figure 2B)**. Retaining multiple ion forms thus recovered complementary information about the enzymes flanking a metabolic intermediate.

To consolidate related signals while retaining evidence from individual ions, we grouped features predicted by the same protein according to their chromatographic retention times, separately within each tissue and ionization mode **(Figure 2C)**. This reduced 37,953 protein–feature associations to 17,299 protein–cluster associations **(Figure 2D; Table S3)**, indicating that roughly half of the raw associations reflected repeated detection of the same metabolite species. Most resulting clusters (66%) still contained only one single mass feature **(Figure 2E)**, including many associations involving low-intensity metabolites for which minor ions were excluded for LASSO analyses because they could not be reliably quantified. Most proteins were associated with only one or a few clusters, whereas a minority predicted many clusters **(Figure 2F)**. To prioritize UnCLAMP associations, we defined a robust outlier threshold as LASSO coefficient deviating from the median by more than three median absolute deviations (MAD). Benchmarking against curated direct protein–metabolite relationships from Rhea^26^ and TCDB^27^ revealed that enrichment increased from 5.2-fold across all associations to 18.4-fold after coefficient filtering and remained substantial when additionally requiring support from at least two concordant mass features **(Figure 2G)**. Applying both criteria yielded 1,269 high-confidence protein–cluster associations, of which 805 included an annotated metabolite feature and 464 involved unannotated clusters **(Figure 2H)**. These filters prioritize relationships supported by multiple measurements without requiring a chemical identity.

### Structural modeling links UnCLAMP associations to biochemical reactions

UnCLAMP nominated a broad range of metabolite–protein relationships, including direct enzymatic interactions and indirect metabolic regulation. To nominate associations reflecting direct biochemical interactions, we integrated UnCLAMP with *in silico* metabolite–protein co-folding. Of the 1,343 proteins involved in 2,126 strong protein–metabolite mass feature cluster associations **(Figure 2H)**, 274 had annotations suggesting direct action on small-molecule metabolites, including metabolite-interconverting enzymes, transporters, acetyltransferases, methyltransferases, and peptidases. For 100 of these proteins, we were able to annotate the chemical formula of the paired 120 metabolites. By considering alternative isomeric metabolite candidates, we assembled 208 protein–metabolite pairs for co-folding analysis **(Figure 3A; Table S4)**.

**Figure 3.**
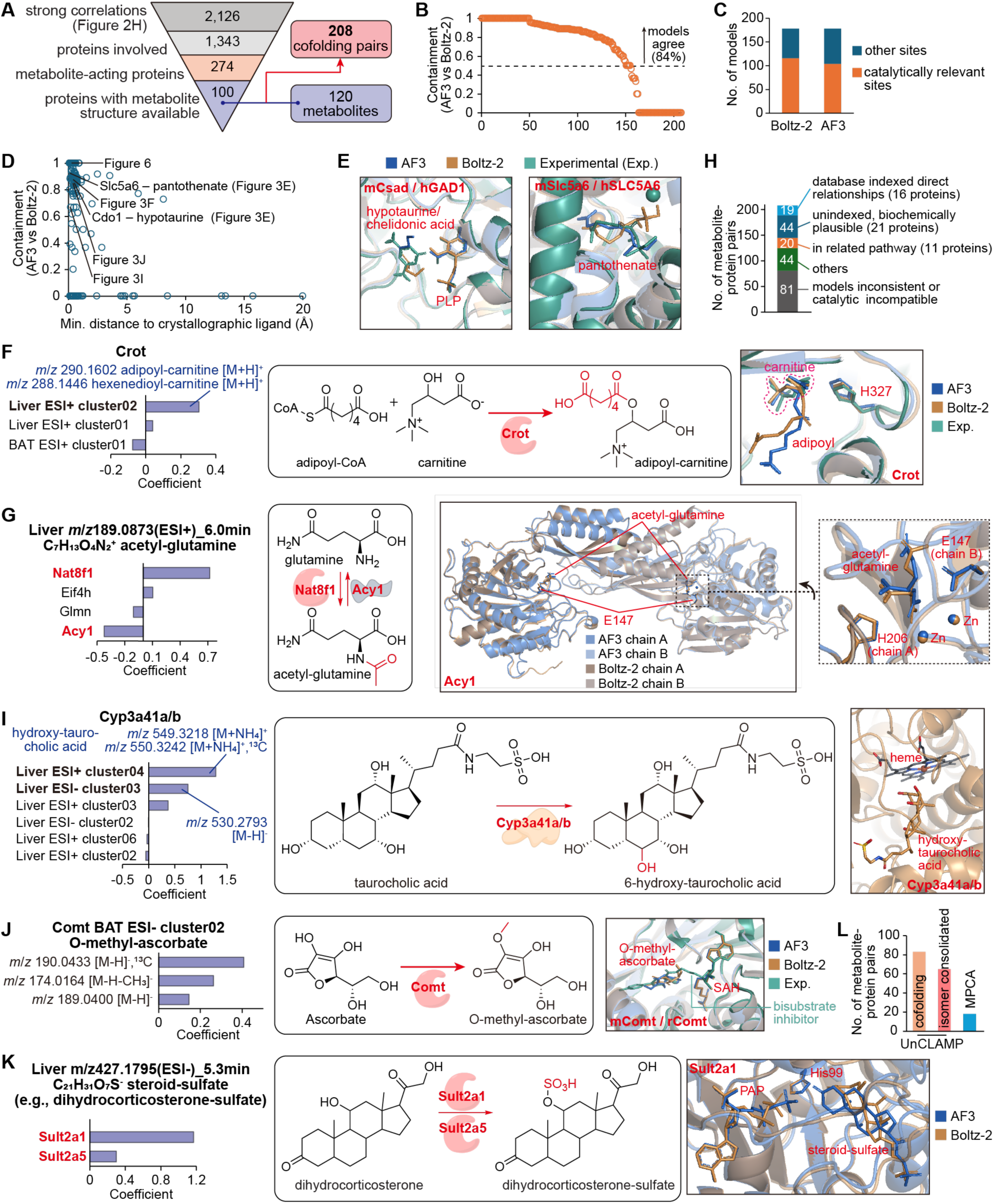
Integrating UnCLAMP with metabolite–protein cofolding prioritizes candidate direct biochemical relationships. **(A)** Selection of protein–metabolite pairs for cofolding analysis. **(B)** Binding-site containment between AlphaFold 3 and Boltz-2 predictions, calculated as the number of shared contacting residues divided by the smaller binding-site residue count. Pairs are ranked by containment (n=208). **(C)** Number of Boltz-2 and AlphaFold 3 predictions with metabolite contacts at annotated functionally relevant sites or other protein regions. **(D)** Binding-site containment versus minimum distance between predicted metabolites and experimentally resolved ligands following structural alignment with Protein Data Bank entries sharing ≥30% sequence identity. **(E)** Predicted complexes of Csad with hypotaurine and Slc5a6 with pantothenate, superposed with experimentally resolved ligand-binding regions of human GAD1 bound to chelidonic acid (PDB: 3VP6) and human SLC5A6 bound to pantothenate (PDB: 9XR0), respectively. AlphaFold 3, blue; Boltz-2, orange; experimental structures, teal. **(F)** UnCLAMP and cofolding suggest dicarboxylic acylcarnitine synthesis by Crot. Left, LASSO coefficients for Crot-associated feature clusters. Center, proposed synthesis of adipoylcarnitine from adipoyl-CoA and carnitine. Right, predicted Crot–adipoylcarnitine complex, with the carnitine moiety overlapping crystallographically resolved carnitine in mouse Crot; AlphaFold 3, blue; Boltz-2, orange; experimental structure, teal. **(G)** UnCLAMP and cofolding suggest deacetylation of N-acetylglutamine by Acy1. Left, LASSO coefficients for N-acetylglutamine predictors. Center, proposed acetylation and deacetylation reactions involving Nat8f1 and Acy1. Right, AlphaFold 3 and Boltz-2 predictions of the Acy1 dimer. **(H)** Classification of 208 modeled protein–metabolite pairs by prior biochemical knowledge and structural compatibility. **(I)** UnCLAMP and cofolding suggest hydroxylation of taurine-conjugated bile acids by Cyp3a41a/b. Left, LASSO coefficients for associated feature clusters. Center, proposed formation of tetrahydroxylated taurine-conjugated bile acids, illustrated with a representative candidate structure. Right, predicted metabolite pose within the Cyp3a41a/b substrate pocket relative to the heme cofactor. **(J)** UnCLAMP and cofolding support O-methylation of ascorbate by Comt. Left, LASSO coefficients for related O-methylascorbate ions. Center, proposed ascorbate methylation reaction. Right, predicted complexes of Comt with O-methylascorbate and S-adenosyl-L-homocysteine (SAH), superposed with the experimentally resolved ligand-binding region of rat Comt bound to a bisubstrate inhibitor (PDB: 5LQA, ligand ID: 619). AlphaFold 3, blue; Boltz-2, orange; experimental structure, teal. **(K)** UnCLAMP and cofolding suggest sulfation of a steroid by Sult2a1. Left, LASSO coefficients for a feature tentatively assigned as dihydrocorticosterone sulfate. Center, proposed sulfation reaction. Right, predicted Sult2a1 complex with the candidate steroid sulfate and adenosine 3’,5’-bisphosphate (PAP); AlphaFold 3, blue; Boltz-2, orange. **(L)** Number of structurally supported UnCLAMP protein–metabolite pairs before and after consolidating candidate metabolite isomers, compared with relationships represented in the original MPCA dataset. See also **Figure S1** and **Table S4**.

We independently modeled protein–metabolite complexes using AlphaFold 3^28^ and Boltz-2^29^ and evaluated agreement between predicted binding sites and their proximity to annotated functional residues. Cofactors or cofactor-derived co-products were modeled together when available. Among 208 pairs modeled, 177 yielded evaluable binding sites from both methods, with 148 (84%) converging on the same protein pocket **(Figure 3B; Table S4)**. 116 Boltz-2 and 104 AlphaFold 3 predictions placed metabolites in contact with annotated active site or substrate site residues **(Figure 3C; Table S4)**. To further assess the biochemical relevance of these predictions, we aligned modeled complexes with all Protein Data Bank entries for each protein or its homologs above 30% sequence identity, measuring every bound heteroatom against the predicted metabolite. 81 proteins had a deposited structure above the identity threshold, and for 58 of these, the predicted pocket overlapped a bound organic ligand, accounting for 105 protein–metabolite pairs **(Figure 3D)**. These include established enzyme or transporter relationships Csad–hypotaurine and Slc5a6–pantothenate **(Figures 1F and 3E)**. Moreover, UnCLAMP revealed positive associations between Crot, a peroxisomal carnitine acyltransferase, and two dicarboxylic acylcarnitines, adipoylcarnitine and hexenedioylcarnitine **(Figures 3F and S1A)**. Co-folding positioned their carnitine moieties at the site occupied by crystallographically resolved carnitine in mouse Crot^30^, suggesting a previously uncharacterized role in dicarboxylic acylcarnitine synthesis beyond its established activity toward monocarboxylic substrates **(Figure 3F)**.

Because some metabolic enzymes assemble into homo-oligomers in which the substrate pocket is formed at a subunit interface, we additionally modeled such proteins as their biological assembly. For example, paralleling the Nat8f1/Acy3 relationship for N-acetylphenylalanine **(Figure 1F)**, N-acetylglutamine was positively predicted by Nat8f1 and negatively predicted by Acy1, suggesting complementary acetylation and deacetylation activities **(Figures 3G and S1B)**. In the dimeric Acy1 model, both methods placed N-acetylglutamine in a pocket at the subunit interface, with its N-acetyl carbonyl oxygen oriented toward the binuclear zinc center and near the catalytic residues Glu147 and His206 contributed by opposing subunits **(Figure 3G)**. These convergent binding poses support the proposed deacetylation of N-acetylglutamine by Acy1 and highlight the importance of modeling biological assemblies.

The nominated interactions spanned transferases, hydrolases, transporters, oxidoreductases, and lyases, including both established biochemical relationships and new associations absent from reaction databases. Among 127 pairs with concordant predictions involving catalytically relevant sites, 19 matched enzyme–metabolite relationships indexed in UniProt/Rhea, Reactome, or KEGG, 64 represented previously unindexed associations **(Figure 3H; Table S4)**. These unindexed nominations included putative tetrahydroxylated taurine-conjugated bile acids positioned within the canonical P450 substrate pocket of Cyp3a41a, with their positive covariation consistent with further hydroxylation of abundant trihydroxylated bile acids **(Figures 3I and S1C)**. Similarly, co-folding positioned S-adenosyl-L-homocysteine at the Comt cofactor site, confirming correct active-site assembly, and placed O-methyl-ascorbate in the adjacent substrate pocket; multiple-feature support from UnCLAMP links Comt to an ascorbate methylation reaction described before the gene was cloned^31^ and absent from current reaction databases **(Figures 3J and S1D)**. Despite distinct dimer arrangements in co-folding models, both methods positioned adenosine 3’,5’-bisphosphate at the cofactor-binding site of Sult2a and accommodated dihydrocorticosterone sulfate within a pocket overlapping those occupied by experimentally resolved cholic acid and hydroxysteroid ligands in related sulfotransferases^32–34^, consistent with sulfation of a steroid with molecular formula C_21_H_32_O_4_ **(Figures 3K and S1E)**.

Together, combining UnCLAMP and metabolite-protein co-folding extends known reaction classes to specific metabolite associations not captured by current biochemical databases **(Figure 3L; Table S4)**, illustrating the expanded biochemical relationships accessible through untargeted covariation.

### The UnCLAMP interface for annotating the uncharted metabolome

To make UnCLAMP relationships accessible for biochemical discovery, we developed a web interface that links searches by metabolite formula or protein identity to feature-, cluster-, and protein-level evidence **(Figure 4).** Feature pages list proteins with nonzero LASSO coefficients; cluster pages show the contributing mass features, including annotated adducts and isotopologues; and protein pages collect the associated clusters. Metabolite pages gather all clusters containing a given annotation and flag clusters with multiple assignments for closer inspection. This organization allows users to assess the evidence behind an association and move between a candidate molecule and its protein predictors.

**Figure 4.**
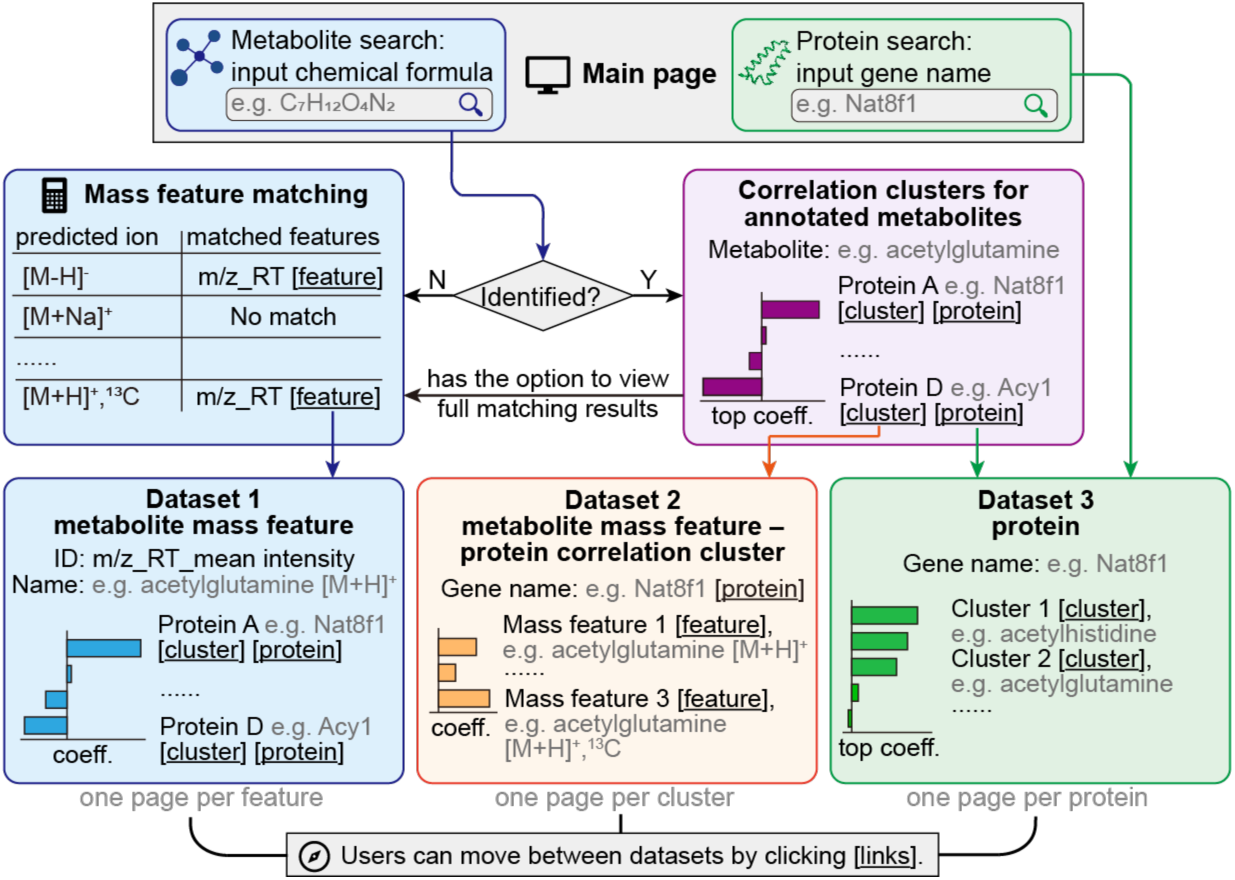
Architecture of the UnCLAMP web resource. Users query by metabolite chemical formula or protein gene name; results link across three interconnected, browsable datasets – mass features, feature clusters, and proteins. See also **Figures S2–S4**.

The interface supports two complementary entry points. Formula searches calculate exact masses for common adducts and isotopologues and match these to detected features within a user-defined tolerance **(Figure S2).** Protein searches accept gene names, aliases, or UniProt accessions and return the associated feature clusters. These linked views allow users to investigate a proposed metabolite identity or explore the biochemical relationships of a protein **(Figure 4).**

This structure enables both targeted inspection of individual associations and broader hypothesis-driven exploration. For example, the two aforementioned acetylated amino acid–enzyme associations **(Figures 1F and 3G)** prompted us to ask whether this relationship extended more broadly across the acetylated amino acid class. We therefore queried 19 acetylated proteinogenic amino acid formulas (leucine/isoleucine as one entry) in UnCLAMP and examined the matched features, clusters, and associated protein predictors. This workflow rapidly found 13 acetylated amino acids in the dataset and revealed the identities of associated acetyltransferases and deacetylases **(Figures S3 and S4A)**. Conversely, we asked whether these enzymes associate exclusively with acetylated amino acids by querying the protein pages of Nat8f1, Nat8l, Acy1, and Acy3. The metabolites most strongly predicted by Nat8f1 were confined to the acetylated amino acid panel **(Figure S4B)**, and Nat8l specifically predicted N-acetylglutamate **(Figure S4C)**. Beyond this panel, Acy1 also showed a weak association with N-acetyllactosamine **(Figure S4D)**, while Acy3 was negatively associated with an unannotated feature that is consistent with N-acetylglutathione **(Figures S4E and S4F)**. Thus, UnCLAMP provides a general framework for extending a single metabolite–protein observation into a broader biochemical question by testing whether structurally related metabolites show convergent covariation patterns across the dataset.

### Using the UnCLAMP interface to prioritize specific regulators of metabolism relevant to physiology and disease

Having established the breadth of the resource, we next asked whether a protein’s prediction profile could distinguish selective metabolic relationships from broader covariation. Coefficient strength and concordance across ions provide internal support for an association; specificity describes how concentrated a protein’s predictions are among metabolite clusters. For example, a putative mitochondrial transporter Ucp3^35^ predicted 96 mass features distributed across 19 retention-time clusters in BAT, encompassing carnitines, nucleotides and amino acids. By contrast, branched-chain alpha-ketoacid dehydrogenase kinase (Bckdk) predicted six features in two liver clusters, with nearly all its predictive weight concentrated in the cluster assigned to ophthalmate **(Figure 5A)**. This selective relationship is consistent with Bckdk influencing the availability of precursors for ophthalmate synthesis through its regulation of competing metabolic reactions, rather than directly catalyzing ophthalmate production^36^.

**Figure 5.**
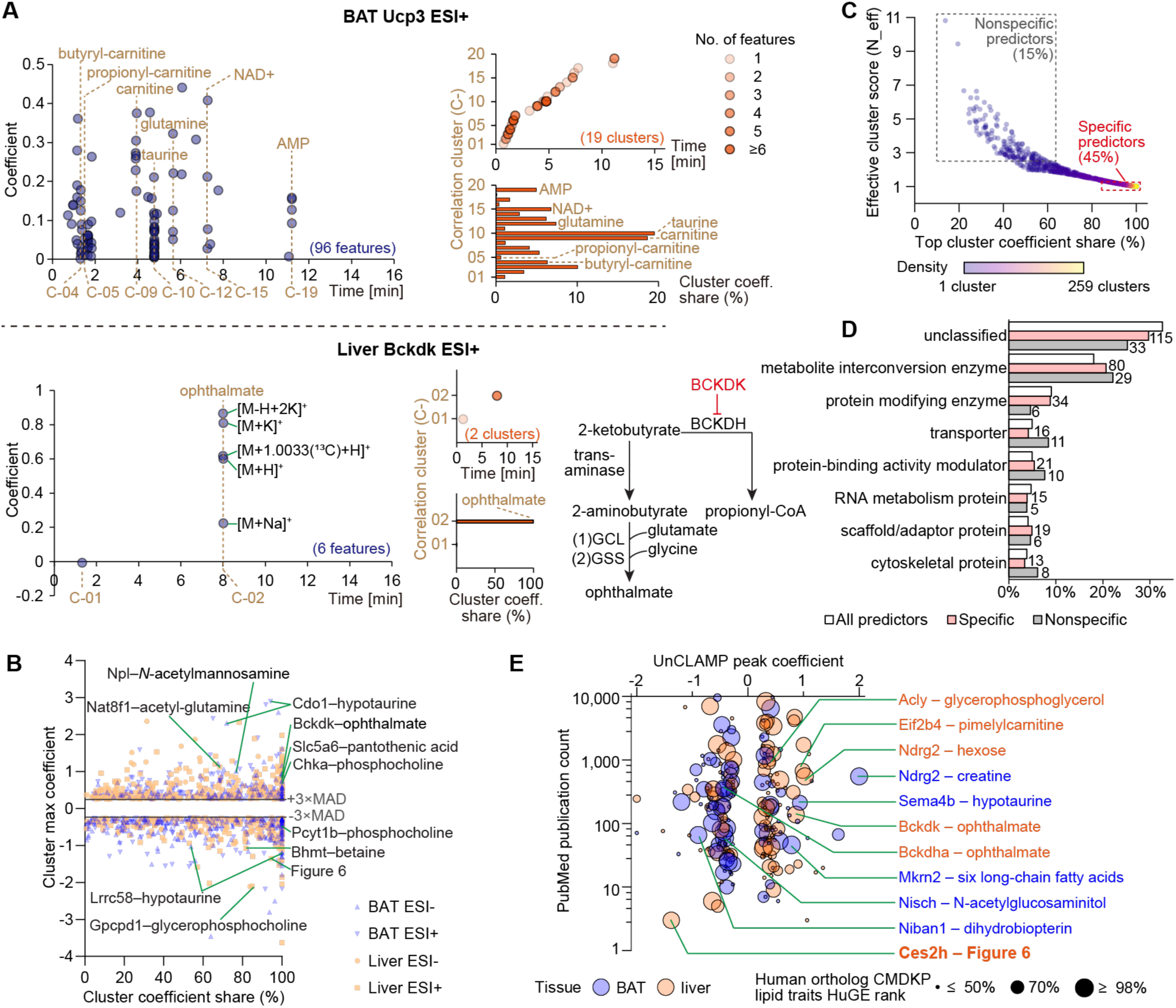
Systematic discovery of proteins predicting specific metabolites. **(A)** Contrasting predictor specificity. For each protein, feature-level coefficients are plotted against retention time (left), features are clustered by retention time (upper right) as in Figure 2C, and the percentage share of each cluster is shown (bottom right). **(B)** Peak signed LASSO coefficient versus the fraction of each protein’s absolute coefficient weight assigned to a cluster. Shown are 1,269 associations involving 986 proteins from Figure 2H. **(C)** Predictor specificity expressed as the effective number of correlated clusters per protein (N_eff), computed by the inverse Simpson index, for the same 986 proteins as in **(B)**. Proteins appearing in both ESI+ and ESI- of a tissue were assigned the mean N_eff. Specific predictors (N_eff<1.25), n = 395; nonspecific predictors (N_eff>2.5), n = 147. **(D)** PANTHER protein-class assignments for all predictors and the specific and nonspecific subsets defined in **(C)**. **(E)** Prediction strength, prior characterization, and human genetic evidence for lipid traits across curated specific predictors (n = 238). Each point is one protein–metabolite cluster association, positioned by peak coefficient and PubMed record count for the mouse gene symbol and its synonyms. Point size, percentile rank of the summed HuGE score in Common Metabolic Diseases Knowledge Portal (CMDKP) among human orthologs of all 9,415 quantified proteins. See also **Figure S5** and **Table S5, S6**.

We quantified this distinction as the effective number of correlated clusters (N_eff) per protein (see **Methods**). This measure is close to one when nearly all a protein’s coefficient weight is concentrated in one cluster **(Figures 5B and 5C, Table S5)**. Among the 986 predictor proteins contributing to outlier protein–cluster associations supported by at least two features **(Figure 2H)**, 395 met the criterion for specific prediction (N_eff < 1.25), whereas 147 showed broadly distributed prediction profiles (N_eff > 2.5). Specific predictors included metabolite-interconverting enzymes, protein-modifying enzymes, protein-binding activity modulators, transporters, and proteins without an assigned functional class **(Figure 5D)**. This class distribution did not differ significantly between specific and nonspecific predictors. Specificity therefore provided a complementary criterion to coefficient strength for prioritizing candidate regulators, including proteins not conventionally annotated as metabolic enzymes.

Finally, we integrated prediction strength and specificity with publication history and human genetic links to metabolic phenotypes to prioritize understudied and clinically relevant candidates for functional analysis **(Figures 5E, S5, Table S6)**. Prior characterization was taken as the number of PubMed records for each mouse gene symbol and its synonyms. Human genetic evidence was taken from the Common Metabolic Diseases Knowledge Portal as Human Genetic Evidence (HuGE) scores summed within each of seven trait categories (anthropometric, cardiovascular, glycemic, hepatic, lipid, metabolite and renal). Mouse proteins were mapped to human orthologs through MGI homology classes, retaining the highest summed score where multiple orthologs were assigned, and scores were expressed as percentile ranks among the 9,322 of 9,415 quantified proteins with an assigned ortholog, corresponding to 8,880 unique human genes. For example, among the genes with the highest lipid-trait HuGE ranks, Bckdk and Bckdha, the regulatory kinase and catalytic subunit of the same complex, are recovered as specific predictors of ophthalmate with opposite coefficient signs consistent with their opposing roles **(Figures 5A and 5E)**. In sum, 102 specific protein predictors have a top-20% HuGE rank in at least one metabolic trait category with candidate metabolite annotations in their associated clusters, including 50 with fewer than 200 PubMed records **(Table S6)**. From this analysis, Ces2h stood out for its strong, selective association and limited prior characterization. We chose it to test whether the associated features could point to a previously unassigned reaction.

### UnCLAMP identifies Ces2h as a dicarboxylic acylcarnitine hydrolase

Ces2h provided a stringent test of whether UnCLAMP could move from an untargeted covariation signal to biochemical function for an understudied and clinically relevant protein. In liver, Ces2h was associated with 22 mass features that collapsed into five retention-time clusters, with essentially all coefficient weight concentrated in a single cluster (N_eff = 1.113) **(Figure 6A)**. The formulas within this and an adjacent cluster formed a homologous series consistent with eight dicarboxylic acylcarnitines spanning multiple chain lengths and degrees of unsaturation **(Figure 6B)**. MS2 analysis of a representative species, C7:0 dicarboxylic acylcarnitine, revealed the diagnostic acylcarnitine fragment at *m*/*z* 85.029 together with the corresponding dicarboxylic acyl-derived acylium ion, supporting the class assignment **(Figure 6B)**. The individual species showed strong inverse relationships with hepatic Ces2h abundance across the Diversity Outbred cohort **(Figure 6C)**. Thus, extension into the untargeted feature space uncovered a coherent metabolite class linked to this poorly characterized enzyme.

**Figure 6.**
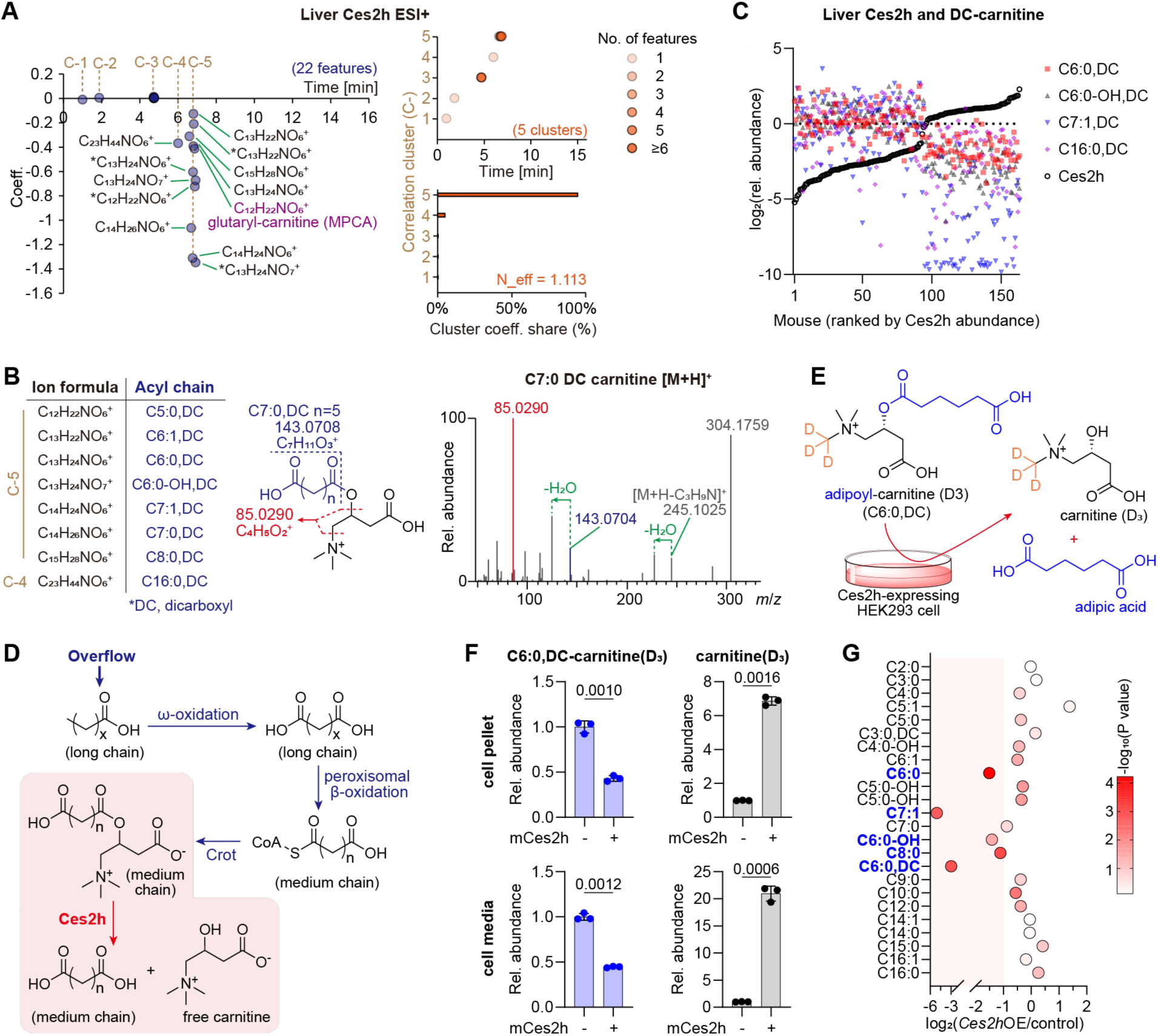
UnCLAMP uncovers Ces2h as a dicarboxylic acylcarnitine hydrolase. **(A)** Ces2h LASSO coefficients for 22 hepatic mass features grouped into five retention-time clusters. Glutaryl-carnitine (highlighted in purple) was the only corresponding metabolite in the original MPCA panel. Nearly all coefficient weight is in a single cluster with related chemical formulas. **(B)** Formula-based assignments of Ces2h-associated dicarboxylic acylcarnitines and representative MS2 spectrum of C7:0 dicarboxylic acylcarnitine. Acyl-chain composition: chain length:unsaturation; DC, dicarboxyl; OH, hydroxylated. Major fragmentation reactions and resulting fragment ions are indicated with MS2 spectra that were derived from pooled metabolite extracts. **(C)** Liver Ces2h abundance and representative dicarboxylic acylcarnitine features across Diversity Outbred mice. Mice are ordered by Ces2h abundance. Number of animals, n=163. **(D)** Proposed metabolic origin of dicarboxyl-carnitines and the hydrolytic step assigned to Ces2h. **(E)** Tracer design: HEK293 cells expressing Ces2h were supplied adipoyl-carnitine labeled with D_3_ on the carnitine moiety, and ester hydrolysis yields labeled free carnitine and adipic acid. **(F)** Relative abundance of the C6:0,DC-carnitine(D_3_) tracer (5 µM) and free carnitine (D_3_) in control and Ces2h-overexpressing HEK293 cells. **(G)** Untargeted profiling of acylcarnitines in control and Ces2h-overexpressing HEK293 cells. C6:0,DC-carnitine derives from the added tracer; all others are endogenous. Ces2h activity extends to medium-chain monocarboxylic acylcarnitines beyond the tested substrate. Data are mean ± SD; n = 3 biologically distinct samples in **(F)** and **(G)**. *P* values were calculated by unpaired two-tailed *t* test with Welch’s correction. See also **Figure S6**.

Dicarboxylic acids are generated through fatty-acid ω-oxidation and subsequently chain-shortened by peroxisomal β-oxidation, providing an auxiliary route for fatty-acid disposal during fasting, diabetes and mitochondrial fatty-acid oxidation defects^12,37–39^, but the enzymatic fate of the corresponding dicarboxylic acylcarnitines has remained unresolved. Indeed, no enzyme with dicarboxylic acylcarnitine hydrolysis activity has been described in the literature. Given the inverse associations and the predicted esterase function of Ces2h, we tested whether it hydrolyzes the carnitine ester to release the free dicarboxylic acid and regenerate carnitine **(Figure 6D)**. HEK293 cells expressing Ces2h were supplied with adipoyl-carnitine carrying a D3 label on the carnitine moiety. Ces2h expression markedly depleted labeled adipoyl-carnitine from both cells and medium while increasing labeled free carnitine in both compartments **(Figures 6E, 6F, and S6A)**. These reciprocal substrate and product changes directly support Ces2h as a dicarboxylic adipoyl-carnitine hydrolase to assign a previously unresolved hydrolytic step in dicarboxylic acylcarnitine turnover.

Untargeted profiling of metabolites with formulas consistent with acylcarnitines further indicated that Ces2h activity was not restricted to adipoyl-carnitine. Ces2h expression reduced the levels of multiple endogenous short- and medium-chain acylcarnitines, most prominently for C6–C8 monocarboxylic species, in addition to the exogenously supplied adipoyl-carnitine **(Figure 6G)**. Because the mouse Ces2 locus has undergone substantial expansion, we next asked whether this activity was shared across family members or conserved in human CES2. Phylogenetic analysis placed Ces2h among multiple mouse Ces2 paralogs and human CES2 **(Figure 7A)**, and matched expression of mCes2h, mCes2a, mCes2c and human CES2 enabled direct comparison of their substrate preferences **(Figures 7B and 7C)**. In lysates from cells separately expressing each CES2-family enzyme, assayed against adipoyl-carnitine and endogenous acylcarnitine pools, only mCes2h efficiently hydrolyzed adipoyl-carnitine and acetyl-carnitine, while mCes2a is less active and more substrate restricted **(Figure 7D)**. Because endogenous pools are small relative to the dynamic range of the assay and some species are hydrolyzed by native lysate activity regardless of CES2 expression **(Figures S6B and S6C)**, we repeated the comparison with ten exogenous acylcarnitine standards, verifying equivalent starting input across genotypes **(Figure S6D)**. mCes2h expressing cells consumed essentially all available C5:0 through C8:0 substrate and was the only enzyme that fully consumed adipoyl-carnitine **(Figures 7E and S6E)**. This selectivity distinguishes the dicarboxylic acylcarnitine activity of Ces2h from a more general acylcarnitine esterase activity within the family.

**Figure 7.**
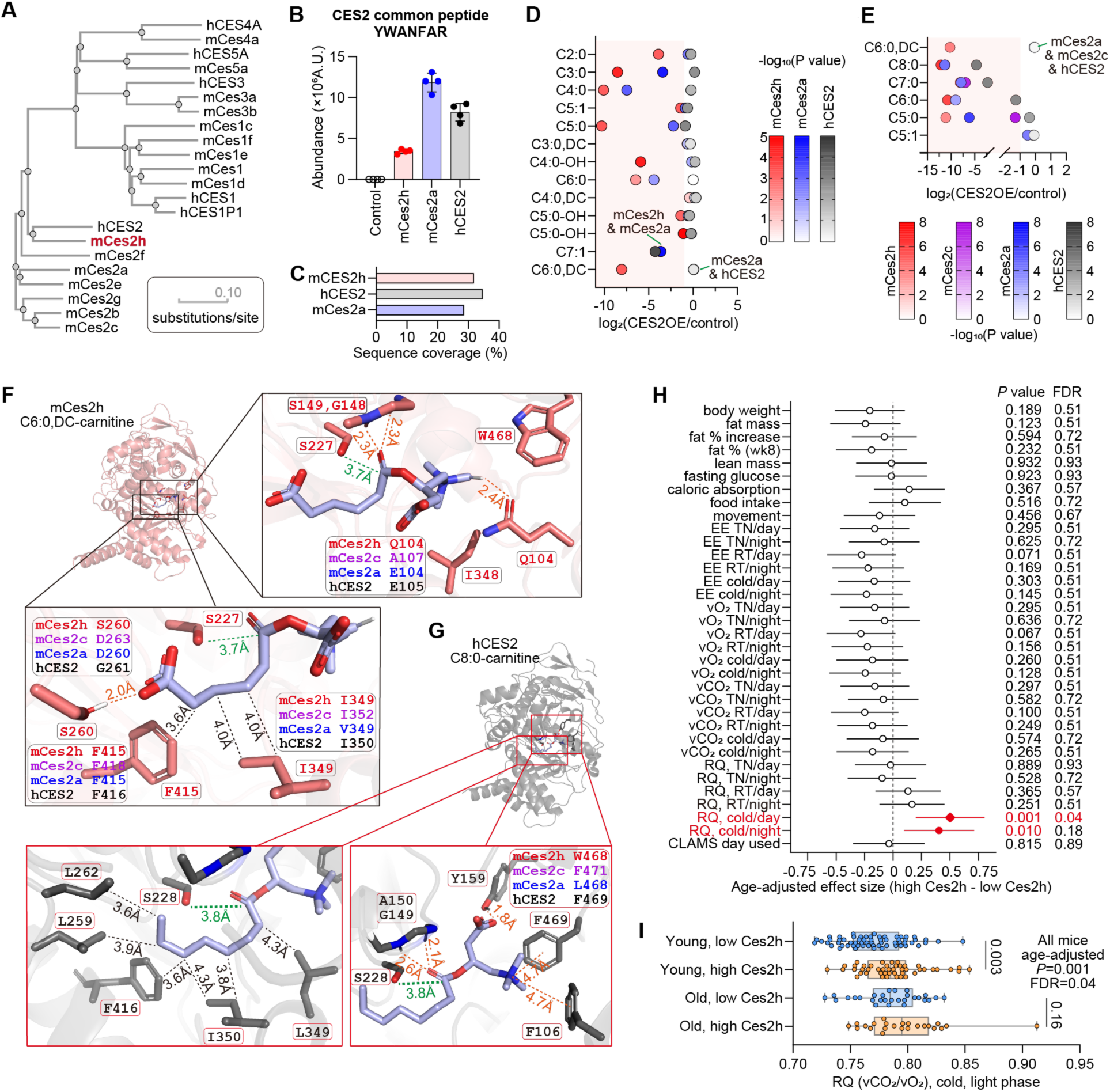
Divergent substrate scope across the CES2 family and association of hepatic Ces2h with metabolic physiology. **(A)** Phylogenetic relationships among mouse and human CES-family proteins. **(B)** Relative expression of CES2-family constructs in HEK293 cells, measured using proteomics quantification of the shared tryptic peptide YWANFAR. **(C)** Sequence coverage of expressed CES2-family proteins using proteomics. In **(B)** and **(C)**, n=4 biologically independent samples. **(D)** Relative abundance of acylcarnitines in lysates from mCes2h-, mCes2a- and hCES2-overexpressing HEK293 cells incubated with substrate. C6:0,DC-carnitine was added to the lysate; all other metabolites were endogenous. **(E)** Substrate panel across CES2-family members using acylcarnitine chemical standards and cell lysates. See **Figure S6E** for the same data as percentage substrate consumption. **(F)** Docked pose of adipoyl-carnitine in mCes2h, with insets showing active-site contacts. Green, distance from the substrate carbonyl carbon to the catalytic serine; orange, potential hydrogen-bonding or cation-π interactions; black, nonpolar contacts. Boxes give the structurally equivalent residue in each CES2-family member. **(G)** Docked pose of octanoyl-carnitine in hCES2, displayed as in **(F).** **(H)** Association of hepatic Ces2h abundance with 34 metabolic traits in 163 female Diversity Outbred mice. Mice were classified as low (n = 93) or high (n = 70) Ces2h by a two-component Gaussian mixture model **(Figure S8A)**. Points show the age-adjusted effect size, the standardized mean difference between high- and low-Ces2h mice in units of the whole-cohort SD, with 95% confidence intervals, estimated by ordinary least-squares (OLS) regression of the *z*-scored trait on Ces2h group and age. n=159 mice for CLAMS-derived traits, 150 for food intake, 162 for caloric absorption and 163 for all other traits. EE, energy expenditure; TN, thermoneutrality; RT, room temperature. **(I)** Light-phase RQ during cold exposure. Young: low, n=62; high, n=46. Old: low, n=28; high, n=23. Boxes show median and interquartile range; whiskers extend to minimum and maximum; each point is one mouse. Data in **(D)** and **(E)** are from n=3 **(D)** and n=4 **(E)** replicate reactions using lysates from biologically distinct samples; *P* values were calculated by unpaired two-tailed *t* test with Welch’s correction. *P* values in **(H)** and **(I)** are from two-sided *t* tests on the age-adjusted OLS model and Student’s *t* tests, respectively, and FDR were calculated by Benjamini-Hochberg procedure. See also **Figures S7, S8**, **Table S7, S8**, and **Data S1**.

Human CES2 showed a distinct substrate profile. Human CES2 is a major determinant of first-pass drug hydrolysis^40^, but its endogenous biochemical functions remain incompletely defined. Previously identified endogenous substrates are principally neutral lipids^15,41,42^. Within the mouse Ces2 family, the only acylcarnitine activity reported to date is that of Ces2c, which was characterized against a single long-chain substrate palmitoyl-carnitine^43^. To our knowledge, acylcarnitines have not previously been identified as endogenous substrates of human CES2, nor has hCES2 been assigned a role in acylcarnitine metabolism. Rather than recapitulating the broad substrate scope of the mouse Ces2 enzymes, hCES2 expressing cells preferentially hydrolyzed medium-chain monocarboxylic acylcarnitines, with strongest activity across approximately C7–C10 and lower activity toward the shorter C5:0 and C6:0 species, placing an apparent chain-length ceiling near C10 **(Figures 7D, 7E, S6E, and S6F)**. These findings therefore identify a previously unrecognized endogenous substrate class for a major human metabolic enzyme and place CES2 as a biochemical node within acylcarnitine metabolism. This assignment is particularly notable given independent evidence linking CES2 to human metabolic physiology: hepatic CES2 activity is reduced in obesity and inversely associated with hepatic diacylglycerol accumulation and insulin resistance, while expression of human CES2 modifies lipid and glucose homeostasis in genetic models^16,17^. Human genetic evidence independently connects the CES2 locus to lipid metabolism: a systematic analysis of the GWAS Catalog identified 29 CES2-associated entries, all involving lipid traits, including total lipids, free cholesterol, cholesteryl esters, HDL cholesterol, triglyceride-to-total-lipid and phospholipid-to-total-lipid ratios, and apolipoprotein A1 **(Figure S7)**^44^.

### Structural basis of mCes2h and hCES2 acylcarnitine hydrolase activity

To investigate which active-site features could explain their distinct substrate preferences, we modeled adipoyl-carnitine in mCes2h and octanoyl-carnitine in hCES2 **(Data S1)**. We scored the resulting docking substrate poses for their catalytic viability (detailed in **Methods**) and determined which protein contacts they made. Such catalytically viable models of adipoyl-carnitine bound to mCes2h positioned the ester carbonyl near the catalytic S227, with additional interactions involving the oxyanion hole formed by backbone amides of G148 and S149 **(Figure 7F; Table S7)**. The carnitine headgroup was recognized through a charge-assisted hydrogen bond between a trimethylammonium methyl and the Q104 side-chain carbonyl (2.4 Å, 151°), an interaction enabled by polarization of the methyl C–H bonds by the adjacent quaternary nitrogen. Notably, S260 formed a hydrogen bond with the terminal carboxylate of adipoylcarnitine, potentially contributing to dicarboxylic substrate recognition. Among CES2-family members, S260 is replaced by aspartate in mCes2a and mCes2c and glycine in hCES2, potentially disfavoring interaction with the terminal carboxylate of medium-chain dicarboxylic substrates through electrostatic repulsion or loss of a polar contact, respectively **(Figure 7F)**.

Docking of octanoyl-carnitine into hCES2 positioned its ester carbonyl near catalytic S228, with the carbonyl oxygen engaged by the oxyanion hole formed by G149 and A150, as in mCes2h. The acyl chain was accommodated within a hydrophobic pocket comprising L259, L262, L349, I350, and F416, with largely conserved hydrophobic character across CES2-family members **(Figure 7G; Table S7)**. The carnitine headgroup adopted a similar overall arrangement to that in the mCes2h model but was recognized differently: in place of the Q104 hydrogen bond, the trimethylammonium group engaged F106 and F469 through cation–π interactions. Both aromatic residues differ in mCes2h, where F469 is replaced by tryptophan, and F106 lies within the same region as the position occupied by Q104 in mCes2h and E105 in hCES2. These models therefore suggest that this region contributes to headgroup recognition across the family, though the specific contacts involved may differ between orthologs. Together, these models suggest that a conserved catalytic and hydrophobic framework accommodates the acyl chain, while variation in residues contacting the carnitine headgroup and terminal carboxylate may underlie the distinct substrate preferences across the CES2 family.

### Hepatic Ces2h abundance associates with fuel utilization during cold exposure

Having linked Ces2h to acylcarnitine turnover, we asked whether natural variation in its hepatic abundance tracked with whole-body lipid utilization. To do so, we examined 34 metabolic parameters across the cohort of 159 Diversity Outbred mice in which Ces2h protein abundance was measured in liver and brown adipose tissue. Ces2h abundance separated the Diversity Outbred cohort into two discrete low- and high-Ces2h states as supported by mixture-model selection **(Figures 6C**, **S8A-C; Table S8)**, consistent with *Ces2h* being under strong local genetic control as previously identified^45^. Across 34 metabolic traits^46^ the strongest association was a higher respiratory quotient (RQ) during cold exposure in high-Ces2h mice **(Figures 7H, 7I, S8D, S8E)**. Strikingly, this difference was specific to the cold-challenged state **(Figures 7H and S8F)**, when energetic demand and dependence on fatty-acid oxidation are greatest, and was robust to adjustment for experimental cohort, body composition, food intake, locomotor activity and energy expenditure **(Figure S8G)**. A higher RQ under these conditions indicates greater reliance on carbohydrate relative to lipid oxidation^47^, suggesting that high Ces2h abundance may characterize animals with a reduced capacity to sustain mitochondrial fatty-acid oxidation during metabolic stress. Given its potent and broad acylcarnitine hydrolase activity, Ces2h may influence substrate selection by regulating acylcarnitine turnover, carnitine recycling, and mitochondrial fuel oxidation. Alternatively, hepatic Ces2h may alter the availability of acylcarnitines as circulating fuels for peripheral tissues, thereby influencing inter-organ fuel partitioning during cold exposure^48^. Thus, the physiological association places the biochemical activity identified by UnCLAMP in a setting where alternative fatty-acid disposal pathways are expected to become most important.

## DISCUSSION

For much of the mammalian metabolome, two questions remain open. What molecule gives rise to a metabolite signal, and which proteins govern its formation and fate? Spectral prediction and synthetic reference libraries have greatly expanded the range of structures accessible to metabolomics. UnCLAMP complements these advances by measuring how metabolite features vary with protein abundance across genetically diverse animals. Starting from a molecular formula, investigators can find matching features and nominate enzymes, transporters, and regulators that may dictate a metabolite’s abundance. Starting from a protein, they can trace its associations across a chemical series to explore the range of substrates on which that protein may act. Even an unidentified feature can provide a readout for protein perturbation, while concordance across related ions helps prioritize associations for testing. *In silico* protein–metabolite co-folding further distinguishes direct biochemical interactions from indirect regulation. Finally, for an understudied gene implicated in human disease, a selective metabolite association can turn a genetic observation into a specific biochemical hypothesis.

The biochemical characterization of Ces2h illustrates how the chemical and biological evidence can inform one another. Dicarboxylic acids arise through fatty acid ω-oxidation and undergo chain shortening in peroxisomes, but the fate of their carnitine esters has remained poorly defined. A series of hepatic features that varied inversely with Ces2h abundance had masses and fragmentation behavior consistent with dicarboxylic acylcarnitines. Together, the chemical class, the direction of covariation, and the structural prediction of esterase activity of Ces2h suggested a specific reaction. Isotope tracing confirmed that Ces2h promotes hydrolysis of adipoylcarnitine to release free carnitine. Structural analysis also revealed a distinction within the enzyme family. Human CES2 preferentially hydrolyzed medium-chain monocarboxylic acylcarnitines, with greatest activity toward C7–C10 species. This substrate preference provides a new path to pursue in light of the established links between CES2 and lipid homeostasis. For example, under what physiological conditions does CES2 contribute to acylcarnitine turnover in humans?

We envision the broader promise of UnCLAMP lies in how the resource can be used to iterate functional relationships between metabolites and proteins at scale. A newly identified metabolite can immediately be placed alongside proteins that predict its abundance. Conversely, an enzyme implicated by human genetics can be examined for selective associations with a particular metabolite class, including features whose structures remain unresolved. Because the associations remain indexed to the measured features, a structural assignment or a biochemical discovery made elsewhere can give an existing observation a new and experimentally testable interpretation.

## MATERIALS AND METHODS

### Untargeted metabolomics data processing and UnCLAMP LASSO regression

LC–MS (amine hydrophilic interaction chromatography–mass spectrometry) raw files from metabolite extracts of BAT and liver tissues from 163 female Diversity Outbred mice were retrieved from MassIVE under accession number MSV000098306^8^, including data acquired in both positive and negative electrospray ionization (ESI) modes. To detect and quantify metabolite features in an untargeted manner, LC–MS raw files were converted to mzML using MSConvertGUI (ProteoWizard) with a 64 bit binary encoding precision, followed by XCMS analyses through Metaboseek (version 0.9.9, https://metaboseek.com)^18^ using default settings and with “Fast peak shapes” functionality selected. The resulting table with features grouped and retention times corrected was then filtered by removing features with fast peak shapes below 0.5 and retaining those with peaks assigned in at least 60 files. TMT-based proteomics data of the same cohort were retrieved from the MPCA study^8^. Both the metabolomics and proteomics data are log2-transformed relative to the mean (metabolites) or bridge (proteins) of each analyte, and missing proteomics values were imputed as 90% of the minimum detected value before log2 transformation for proteins detected in at least 60 samples. For each metabolite mass feature, protein abundances were used as predictors in a LASSO regression^49^ as described^8^, implemented in R (version 4.4.2) using package glmnet. Models were evaluated by 10-fold cross-validation, with approximately 90% of samples used for model fitting and 10% held out in each fold. The regularization parameter was selected using the one-standard-error criterion (λ1se). Proteins with non-zero coefficients were retained as predictors. Models were fit separately for each tissue and ESI mode.

### Metabolite identification and feature annotation

UnCLAMP metabolite identification incorporated MS2 evidence in addition to the MS1 mass and standard-based retention-time matching used in MPCA. LC–MS1–MS2 analyses of pooled metabolite extracts were performed on an UltiMate-3000 TPLRS LC coupled to a Q-Exactive HF-X mass spectrometer equipped with a HESI ion source (Thermo Fisher Scientific). Chromatography and general mass spectrometry methods are the same as previously described^8^. MS1–MS2 data were acquired using either ESI+ or ESI- and separately for BAT and liver: for MS1, orbitrap was operated at a resolution of 60,000, AGC target 1e6, maximum injection time 100 ms, scan range *m*/*z* 70 – 750; for MS2, top 5 ions were triggered with minimum AGC target 8.0e3, intensity threshold 1.6e5, an isolation window of 1.5 *m*/*z*, and 10 s exclusion, orbitrap resolution was 30,000, and stepped collisions were applied (35, 50, 80, normalized).

Raw MS1–MS2 data files acquired from pool samples were processed using Compound Discoverer (Thermo Fisher Scientific, version 3.5) through a “max ID” workflow, including feature grouping, compound assembling, composition prediction, and database searches against mzCloud (https://www.mzcloud.org), Mass Lists (including HMDB v5^20^), and ChemSpider (https://www.chemspider.com). Adduct detection considered all 34 forms to minimize assignment of related ions to separate compounds. Compounds sharing a molecular formula within 1 min were merged into a single group. Metabolite mass features (from Metaboseek described above) were matched to Compound Discoverer compounds within a mass error range of 3 ppm and a retention time range of 1 min. To extract confident identifications, the candidates were manually curated based on three criteria: (i) MS1-level evidence, including mass accuracy and agreement of observed isotopic patterns with predicted elemental compositions; (ii) concordance of experimental MS2 spectra with reference spectra from authentic standards in mzCloud; and (iii) biological plausibility of the proposed annotations. For each tissue and ESI mode, a list of consistently detected compounds for manual curation was generated by analyzing eighteen MS1 files and one MS1–MS2 file acquired during MPCA data collection using an untargeted metabolomics workflow in Compound Discoverer (Thermo Fisher Scientific, version 3.3 SP3). Metabolite identifications were further manually consolidated from MPCA standard library matches and Compound Discoverer annotations, with each assignment classified according to its supporting evidence. Fifteen common adducts and isotopologues ([M-H]^-^, [M+Cl]^-^, [M+CH_3_COO]^-^, [M+H]^+^, [M+Na]^+^, [M+NH_4_]^+^, [2M±H]^±^, ^15^N, ^13^C, ^34^S, ^15^N and ^13^C, ^18^O, ^13^C_2_, loss of H_2_O in both ESI modes, loss of NH_3_ in ESI+) were annotated by exact mass difference from a co-eluting (± 0.1 min) identified feature.

### Retention-time clustering of protein-correlated features

For each protein, correlated features within a tissue and ESI mode were ranked by retention time and merged where consecutive retention times differed by ≤0.1 min. Zero-coefficient features were excluded before clustering. Clusters were numbered per protein in ascending retention-time order.

The peak coefficient of a cluster was defined as the largest-magnitude LASSO coefficient among its member features. An outlier threshold was defined as a peak LASSO coefficient deviating from the dataset median by more than three median absolute deviations (MAD) determined using R’s mad() function (R version 4.6.1), resulting in coefficient cutoffs at 0.257 and -0.255.

### Benchmarking prioritization filters against curated protein–metabolite relationships

Metabolites were manually mapped to ChEBI identifiers (https://www.ebi.ac.uk/chebi) and expanded using the pH 7.3 microspecies mapping, retaining both the original and mapped identifiers for matching. Established enzyme–metabolite relationships were retrieved from Rhea (https://www.rhea-db.org/help/download)^26^, including UniProt-to-Rhea reaction mappings (rhea2uniprot_sprot.tsv), reaction identifiers (rhea-directions.tsv), ChEBI major-microspecies mappings at pH 7.3 (chebi_pH7_3_mapping.tsv), and reaction-associated ChEBI identifiers (rhea_reaction_chebi.tsv). Transporter–substrate relationships were obtained from a previously compiled, manually curated MPCA dataset based on the Transporter Classification Database (TCDB)^27^, provided as human gene–ChEBI pairs. Human proteins were mapped to mouse using one-to-one orthology assignments from Mouse Genome Informatics (https://www.informatics.jax.org/downloads/reports/HOM_ProteinCoding.rpt), excluding the ones lacking an unambiguous ortholog. A pair was considered testable only where both the protein was quantified and the metabolite mapped. Enrichment was calculated relative to a metabolite-matched background of quantified proteins. For each metabolite, the number of selected proteins was preserved, and the expected number of curated interactions was calculated using a hypergeometric distribution defined over the quantified-protein background. Fold enrichment was calculated as the ratio of observed to expected direct interactions. Three association tiers were evaluated: all LASSO-selected correlations, correlations passing the MAD-based coefficient threshold (>0.257 or <-0.255), and correlations additionally supported by at least two mass features. One-sided exact *P* values were calculated from the upper-tail probabilities of the summed metabolite-specific hypergeometric distributions, obtained by convolution. Analyses were performed in Python (version 3.13) using NumPy and pandas, with Matplotlib for visualization.

### Protein–metabolite cofolding

For protein–metabolite pairs with strong cluster-level UnCLAMP associations **(Figure 2H)** and only retaining proteins potentially directly act on metabolites, associated metabolite candidate structures were specified as isomeric SMILES; where several isomers were consistent with one formula, each was modeled separately. Complexes were predicted independently with AlphaFold 3^28^ and Boltz-2^29^, using 2 seeds × 5 samples for AlphaFold 3 and 5 samples per pair for Boltz-2. Cofactors were included where defined for the protein. Proteins annotated as obligate homo-oligomers were additionally modeled as their biological assembly.

Binding sites were defined as residues with any heavy atom within 4.5 Å of a metabolite heavy atom in the consensus pose, retaining only residues with mean per-atom pLDDT above 70. A pair was considered evaluable when both methods returned a site of at least four such residues; pairs below this threshold were classified as uninformative rather than as disagreements. Agreement between methods was assessed as binding-site containment, the number of shared residues divided by the size of the smaller site, with agreement called at ≥0.5.

Predicted sites were compared with curated active-site residues and with UniProt BINDING annotations. Overlap with annotated residues was treated as descriptive rather than diagnostic, since it indicates which pocket a pose occupies but not whether that pocket is correct for the metabolite, and since for cofactor-dependent enzymes the annotated residues frequently coordinate the cofactor rather than contact the substrate.

For each protein, all Protein Data Bank entries for that protein or its homologs sharing at least 30% sequence identity were superposed onto the model, and the distance from the predicted metabolite to every bound heteroatom was measured centroid-to-centroid. Heteroatoms were classified as organic ligands, crystallization additives or lone metal ions; additives were labeled rather than removed, and each protein was called by the strongest heteroatom overlapping any of its poses.

Pairs reported as having structural support were then curated manually. Retained pairs were required to show concordant predictions together with at least one of: contact with curated active-site residues; placement within 4.5 Å of a modeled cofactor; or overlap with an experimentally resolved organic ligand. For pairs modeled as oligomers, the interface pose was inspected directly, and distances between the metabolite and catalytic residues contributed by each subunit were measured. For pairs overlapping a deposited organic ligand, the identity of that ligand was examined, and pairs were excluded where the overlapping species marked a cosubstrate site rather than the site the nominated metabolite would occupy. Each retained pair was classified against UniProt/Rhea, Reactome and KEGG as an indexed relationship, an unindexed but biochemically plausible or pathway-related association, or an association that could not be assigned.

### UnCLAMP web resource

The UnCLAMP web resource is implemented as a collection of interlinked HTML pages. Page templates were written in HTML and populated programmatically using Python to generate feature-, cluster-, metabolite-, and protein-centric views. Formula queries calculate exact masses for the neutral molecule together with eight most common adducts and isotopologues sufficient for metabolite retrieval ([M-H]^-^, [M+Cl]^-^, [M+H]^+^, [M+Na]^+^, ^15^N, ^13^C, ^18^O, ^13^C_2_) and match these against detected features within a user-defined mass tolerance (default, 10 ppm; **Figure S2**). Source code is available at https://github.com/BingsenZhangDFCI/UnCLAMP.git, and the resource is accessible at https://chouchanilab.com/UnCLAMP.

### Predictor specificity

For each protein, each cluster’s contribution was calculated as the sum of the absolute LASSO coefficients of its mass features divided by the total absolute coefficient sum across all clusters associated with that protein. Specificity was calculated as the inverse Simpson index^50^ (effective number of correlated clusters, 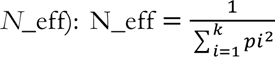 where *k* is the number of clusters associated with the protein and *pi* is the share. Specificity was quantified separately for each tissue and ESI mode and merged to the mean within each tissue. Calculations were performed in R (version 4.6.1).

### Integration of UnCLAMP associations with human genetic evidence and publication history

All 9,415 quantified mouse proteins were mapped to human orthologs in two steps. UniProt accessions were converted to MGI gene identifiers using the UniProt ID mapping service, and mouse genes were then matched to human genes sharing a homology class (DB Class Key) in the MGI human–mouse homology report (HOM_MouseHumanSequence.rpt, accessed October, 2026)^51^. Gene-level Human Genetic Evidence (HuGE) scores were retrieved for human orthologs of all quantified mouse proteins from the Common Metabolic Diseases Knowledge Portal (http://hugeamp.org)^44^ through its BioIndex REST API accessed in October 2026. HuGE scores were summed across phenotype traits within each of seven portal groups related to metabolism (anthropometric, cardiovascular, glycemic, hepatic, lipid, metabolite, and renal). The maximum summed score per group was used for proteins with multiple human orthologs.

The number of publications for each gene was retrieved from PubMed through the NCBI Entrez Programming Utilities (E-utilities) accessed on 10 November 2026. For each protein, the primary gene name and all synonyms listed in UniProt were each searched in the title and abstract fields and combined with the OR operator. The total number of matching references was recorded.

### Plasmids and cell culture

Expression plasmids encoding mouse Ces2h (NM_001272045.2), Ces2a (NM_133960.5), Ces2c (NM_145603.2), and human CES2 (NM_003869.6) were generated by VectorBuilder under a CMV promoter without tag. HEK293 cells obtained from ATCC were cultured in DMEM supplemented with 10% FBS at 37 °C and 5% CO_2_ and were routinely tested for mycoplasma contamination.

Cells were transfected at approximately 50% confluency using Lipofectamine 3000 (Thermo Fisher Scientific). For each well (6-well plate format), 5 µg plasmid DNA was combined with 10 µL P3000 reagent and 5.63 µL lipofectamine 3000 in Opti-MEM (Thermo Fisher Scientific), and the resulting complexes were added directly to cells maintained in antibiotic-free medium^52^. Reagent amounts were scaled proportionally for other culture formats. For substrate-consumption experiments, acylcarnitine was added together with the DNA–lipid complexes, and cells were incubated for 72 h. For lysate-based assays, the medium was replaced 24 h after transfection, and cells were harvested 48 h after media change.

### Acylcarnitine hydrolysis assays

For live cell substrate-consumption experiments, adipoyl-L-carnitine-(N-methyl-D_3_) lithium salt (Sigma-Aldrich) was added to 5 µM in 0.5 mL media each well (24-well plate format) at the start of plasmid transfection and incubated for 72 h. Small molecules in cell medium and PBS-washed cell pellets were extracted using -20 °C pre-chilled methanol and 90% methanol in water, respectively. Cell-free and FBS-free medium were analyzed separately. Macromolecules were precipitated in -80 °C for 1 h. For lysate assays, cell pellets from a confluent 10-cm plate of mouse or human CES2-expressing or control cells were lysed in 200 µL 5% glycerol in PBS and incubated on ice for 30 min with interval vortexing. Lysates were cleared by centrifugation at 17,000 *g* for 10 min at 4 °C. For each reaction, 15 µL resulting supernatant was incubated with 1 µL mixture of acylcarnitines for 16 h at 37 °C or quenched immediately (0 h control). The acylcarnitine substrate mixture included 45 µM C14:0 myristoyl-L-carnitine chloride, 45 µM C12:0 lauroyl-L-carnitine chloride, 45 µM C10:0 decanoyl-L-carnitine chloride, 7.5 µM C6:0,DC adipoyl-L-carnitine, 7.5 µM C8:0 octanoyl-L-carnitine chloride, 7.5 µM C8:1 trans-2-octenoyl-L-carnitine, 7.5 µM C7:0 heptanoyl-L-carnitine chloride, 7.5 µM C6:0 hexanoyl-L-carnitine chloride, 7.5 µM C5:0 2-methylbutyryl-L-carnitine, and 7.5 µM C5:1 tigloyl-L-carnitine chloride; long-chain substrates were used at higher concentration due to CES2-independent consumption in the lysate. All acylcarnitine standards were purchased from Cayman Chemical except that C6:0,DC was purchased from Avanti Research. Reactions were quenched through addition of 144 µL of pre-chilled methanol and incubated in -80 °C for 1 h. The insoluble materials were removed through centrifugation at 17,000 *g* for 15 min at 4 °C, and the resulting supernatants were analyzed using mass spectrometry.

### Verification of comparable expression using proteomics

CES-expressing HEK293 cells were washed off plates by ice-cold PBS, and the cell pellets were lysed in RIPA Lysis and Extraction Buffer (Thermo Fisher Scientific) with additional 1% sodium dodecyl sulfate, cOmplete EDTA-free Protease Inhibitor Cocktail (Roche), benzonase (MilliporeSigma) at 1 µL/mL buffer. Protein concentration was measured using BCA assay (Thermo Fisher Scientific), and 40 µL lysates (0.25 mg/mL protein) were reduced by 5 mM dithiothreitol at 37 °C for 30 min, alkylated by 15 mM iodoacetamide at room temperature for 30 min in dark. Proteins were bound to 200 µg Sera-Mag carboxylate-modified magnetic particles (1:1 mixture of E3 and E7 1 µm beads, Cytiva) after adding one sample-volume of ethanol. The beads were washed three times with 100 µL 80% ethanol in water, and proteins were digested with beads by trypsin (Promega) and LysC (FUJIFILM Biosciences) at 37 °C overnight at a protein-to-enzyme ratio of 1:50 and 1:100, respectively. Peptides were further desalted using StageTips, reconstituted in 0.1% formic acid in water, and loaded onto Evotip (Evosep) for mass spectrometry analysis.

Proteomics analyses were performed using Evosep ONE LC (Evosep Biosystems) coupled to a timsTOF HT mass spectrometer equipped with CaptiveSpray ionization source (Bruker). Peptides were separated using a PepSep C18 Column (15 cm × 150 µm, particle size 1.5 µm) and a 30 SPD (44-min) method on Evosep One. The mass spectrometer was operated under parallel accumulation serial fragmentation (PASEF) mode for data-independent acquisition (DIA-PASEF) using the following parameters: spray voltage +1.6 kV, dry gas flow 3 L/min at 180 °C, scan *m*/*z* range 100–1700, mobility (1/K_0_) range 0.60–1.60 V⋅s/cm^2^, ramp time 75 ms, accumulation time 75 ms, 1 MS1 scan followed by 20 MS2 ramps and 60 optimized MS2 windows spanning 350-1250 Da. Linear mobility-dependent collision energy was applied: 20 eV at 0.60 V⋅s/cm^2^ and 59 eV at 1.6 V⋅s/cm^2^.

Data analyses were performed using DIA-NN (version 2.3.0) using developer-recommended settings including mass error settings of 15 ppm for both MS1 and MS2. *In silico* predicted library was generated from a FASTA file (UP000005640) added with mouse Ces2 sequences retrieved from UniProt (http://www.uniprot.org). Retention-time dependent normalization was applied in DIA-NN. Peptides detected in all samples of at least one group were retained. Within each group, missing values were imputed with the group median when detection was ≥75%, set to zero when detection was 0%, and otherwise imputed with the median of all detected values. Expression was verified by quantitative proteomics of a tryptic peptide (YWANFAR) shared across CES2-family members and by sequence coverage.

### Acylcarnitine quantification

LC–MS analyses of metabolite extracts were performed on a Vanquish HPLC System coupled to an Exploris 120 mass spectrometer equipped with a HESI ion source (Thermo Fisher Scientific). Metabolites were separated on an XBridge Premier BEH amide column (100 mm × 2.1 mm, particle size 2.5 µm) maintained at 35 °C using a flow rate of 0.4 mL/min during the analyses^53,54^. Mobile phase A was 95:5 acetonitrile/water with 10 mM ammonium acetate and 0.1% formic acid; mobile phase B was 50:50 acetonitrile/water with 10 mM ammonium acetate and 0.1% acetic acid. A 15-min A/B gradient method was as follows: being isocratic at 5% B for 1.5 min, linearly increasing to 98% B over 7.5 min, being isocratic at 98% B for 1 min, linearly decreasing back to 5% B in 0.1 min, and holding at 5% B until the end of the run. Mass spectrometer was operated in positive ESI mode with a spray voltage of 3.5 kV scanning MS1 *m*/*z* 70−800 at 120,000 resolution, standard AGC target, and RF Lens 70%. MS1–MS2 data were also acquired when performing untargeted analyses: orbitrap was operated at a resolution of 60,000 for MS1 and 30,000 for MS2, RF Lens 70%, top 4 ions at an isolation window of 1.2 *m*/*z* were triggered for MS2, exclusion was applied to *m*/*z* within ±5 ppm and 10 s retention time, and 20%, 40%, 60% stepped normalized collisions were applied. The source settings were as follows: ion transfer tube temperature 320 °C; vaporizer temperature 350 °C; sheath gas 50 AU; auxiliary gas 10 AU; sweep gas 1 AU. The mass spectrometer was calibrated with FlexMix calibration solution (Thermo Fisher Scientific). LC system was controlled by Chromeleon software, and the mass spectrometer was controlled by Xcalibur software (Thermo Fisher Scientific).

Quantification of acylcarnitines was performed through integration of the corresponding [M+H]^+^ peaks (±5 ppm) in extracted ion chromatograms using Freestyle software (Thermo Fisher Scientific) or retrieved from peak area values of retention time- and *m*/*z*-matched compounds in Compound Discoverer software (version 3.3 SP3, Thermo Fisher Scientific). Retention times of acylcarnitines were verified using chemical standards. Compound Discoverer analyses were performed as “Metabolite identification and feature annotation” section except that only compounds with a peak shape score ≥3 in group sample size were included. To identify acylcarnitines, compounds with a chemical formula containing “N O4” or “N O6” were manually examined for chemical formula, MS2 evidence, and elution profiles.

### Phylogenetic analysis

Protein sequences for human and mouse carboxylesterase family members were retrieved from UniProt and aligned using Clustal Omega through the EMBL-EBI Job Dispatcher (https://www.ebi.ac.uk/jdispatcher/msa/clustalo)^55^. A neighbor-joining phylogenetic tree was generated from the multiple-sequence alignment and visualized with branch lengths representing substitutions per site.

### Focused docking of acylcarnitines into mCes2h and hCES2

Structures for mouse Ces2h and human CES2 were retrieved from AlphaFold Database v6 (https://alphafold.ebi.ac.uk/) using UniProt accession codes F6Z9B9 (mCes2h) and O00748 (hCES2)^56–58^, and catalytic residues (hCES2: S228, E345, H457; mCES2: S227, E344, H456) were mapped by sequence and structural alignment to the mouse Ces2c crystal structure (PDB 8AXC)^59^. Signal peptides, residues 1–25 for mCes2h and 1–26 for hCES2, were removed. Hydrogens were added at pH 7.4 with PDB2PQR/PROPKA^60,61^, the catalytic histidine was set to the HID tautomer, and each receptor was minimized using ff14SB/GBn2^62–64^ before conversion to PDBQT with Meeko^65^. The fidelity of the catalytic triad (Ser-Oγ ··· His-NE2 < 3.5Å, His-ND1 ··· Glu-O < 3.5Å) was confirmed. Adipoyl-L-carnitine (net charge -1) and octanoyl-L-carnitine (net charge 0) were constructed in their physiological zwitterionic states. Conformers were generated with ETKDGv3 and minimized with MMFF94^66^. Substrates were docked 20 runs with AutoDock Vina 1.2^67^ into a 26 Å×26Å×26Å box oriented at the geometric centroid of catalytic Ser-Oγ and the oxyanion-hole backbone nitrogens. The top 10 poses from each run were kept.

Implicit-solvent relaxation, pose ranking, and contact assignment. A pose was defined as nominally productive if the ester carbon lay within 4.5 Å of Ser-Oγ and at least one oxyanion-hole nitrogen lay within 3.5 Å of the carbonyl oxygen, consistent with near-attack geometry for serine hydrolases^68,69^. Each nominally productive pose was energy-minimized in OpenMM with GBSA-OBC implicit solvent, ff14SB for the protein, and OpenFF Sage 2.2.1 with NAGL AM1-BCC-like charges for the ligand^62,70–72^. The substrate and side chains within 5 Å of the ligand were allowed to move without positional restraints, while the catalytic triad was weakly restrained. Minimized complexes that no longer met the nominally productive criteria, or that did not pass PoseBusters^73^ physical plausibility tests, were discarded.

Surviving poses were clustered by ligand heavy-atom RMSD ≤ 2.0 Å. Each pose was assigned a catalytic geometry score (CGS) incorporating attack distance, Bürgi–Dunitz angle^69^, mean oxyanion-hole NH···O distance, and histidine–leaving-group distance, according to the weighting and geometric bins. The emerging clusters did not stratify appreciably by Vina energies nor CGS score. Therefore, the pose displayed for mCes2h was the highest-CGS member of the cluster with the highest proportion of nominally productive poses. For hCES2, the octanoyl pose from the cluster with the second highest proportion of productive poses was kept, as the most frequent cluster placed the carboxylate headgroup ∼3Å from Ser228-Oγ, which would likely interfere with catalysis. Hydrogen bonds, cation–π interactions, CH···O contacts, and van der Waals contacts were assigned using standard geometric criteria. All docking results are provided in **Data S1**.

### Hepatic Ces2h abundance and metabolic trait associations

Liver Ces2h abundance in 163 Diversity Outbred mice was modelled with Gaussian mixture models containing one, two or three components, with each component allowing to have its own mean and variance. Models were fitted by maximum likelihood (expectation–maximization, 20 random initializations) and compared using the Bayesian information criterion^74^. Each mouse was assigned to the component with the higher posterior probability. Analyses were performed in Python (version 3.13) using scikit-learn (GaussianMixture), NumPy, SciPy, and pandas.

The 34 metabolic traits data were retrieved from the previous study that exact same animal individuals were measured^46^. Each trait was standardized to z-scores across all mice with data for that trait and modelled by ordinary least-squares linear regression with Ces2h group (high vs low, defined as above) and age as covariates. The association was reported as the age-adjusted standardized mean difference between high- and low-Ces2h mice, in units of the whole-cohort standard deviation, with its 95% confidence interval, two-sided *P* value, and Benjamini–Hochberg procedure-adjusted FDR. The test was performed using R (version 4.6.1).

To account for multiple testing across 34 correlated traits, a family-wise error rate (FWER) was estimated by permutation^75^. Ces2h group labels (“high” or “low”) were randomly permuted 5,000 times among mice within each age group. In each permutation, all 34 traits were tested as above and the smallest *P* value was recorded. The results are a null distribution of the minimum *P* expected by chance. The family-wise *P* value for each trait was calculated as (*b*+1)/5001, where *b* is the number of permutations whose minimum *P* was less than or equal to that trait’s observed *P* value^76^. Analyses were performed in Python (version 3.13) using NumPy, SciPy (ttest_ind), pandas, and matplotlib.

### Statistical analysis

Statistics methods for analyses of associations between hepatic Ces2h abundance and metabolic traits have been detailed above. Cell and lysate experiments were compared by unpaired two-tailed *t*-tests with Welch’s correction performed in Excel (Microsoft 365).

### Animal ethics

All animal experiments^8,46^ underlying the datasets analyzed in this study were approved by Institutional Animal Care and Use Committee of the Beth Israel Deaconess Medical Center.

## AI Disclosure

OpenAI ChatGPT and Anthropic Claude were used to assist with drafting, debugging, and refining analysis code. All AI-assisted code was reviewed, modified as needed, and tested by the authors before use in the analyses. The authors retained responsibility for the analysis design, implementation, validation, and interpretation of the results. During the preparation of this work, the authors used Anthropic Claude to proofread the language and readability of the manuscript. The authors reviewed and edited the content as needed and take full responsibility for the content of the publication.

## Data availability

Raw MS1–MS2 data of pooled tissue extracts from Diversity Outbred mice and all data used for untargeted comparison of human or mouse *CES2*-expressing and control cells are available in the MassIVE database under accession number MSV000103746 (password: MPCA2). Proteomics characterization of human or mouse *CES2*-expressing and control cells Proteomics data are available in the ProteomeXchange under accession number PXD086654 (token: uHq1qPGKDxIM). Protein–feature, protein–cluster, protein–metabolite associations are available in Supplementary Tables and https://chouchanilab.com/UnCLAMP.

## Code availability

R and Python scripts for LASSO regression, retention time-based protein–feature correlation clustering, protein–metabolite correlation prioritization, association of Ces2h abundance with metabolic traits, and website development have been deposited at GitHub (https://github.com/BingsenZhangDFCI/UnCLAMP.git).

## ACKNOWLEDGEMENTS

The authors thank Haopeng Xiao and Marion Pang for helpful discussions regarding this study.

## AUTHOR CONTRIBUTIONS

Conceptualization: BZ, ETC.

Investigation: BZ, EKH, SY, NFP.

Visualization: BZ, EKH. Supervision: ETC, NFP.

Funding acquisition: ETC, NFP, BZ.

Writing – original draft: BZ, ETC.

Writing – review and editing: all authors.

## FUNDING

This work was supported by The Lavine Family Fund (E.T.C.), NIH 1DP2GM170825 (N.F.P.), R00GM135519 (N.F.P.), American Heart Association Postdoctoral Fellowship 26POST1560860 (B.Z.), and NIH F32DK146509 (E.K.H.). E.T.C. is an HHMI Investigator.

## CONFLICTS OF INTEREST

E.T.C. is a co-founder, equity holder, and board member of Matchpoint Therapeutics, a co-founder and equity holder in Aevum Therapeutics, and paid consultant for WndrHLTH. The Polizzi lab receives or has received research funding from Anvia Therapeutics. B.Z. is a paid consultant for Aevum Therapeutics. The other authors declare no competing interests.

## SUPPLEMENTARY MATERIAL

**Figure S1.**
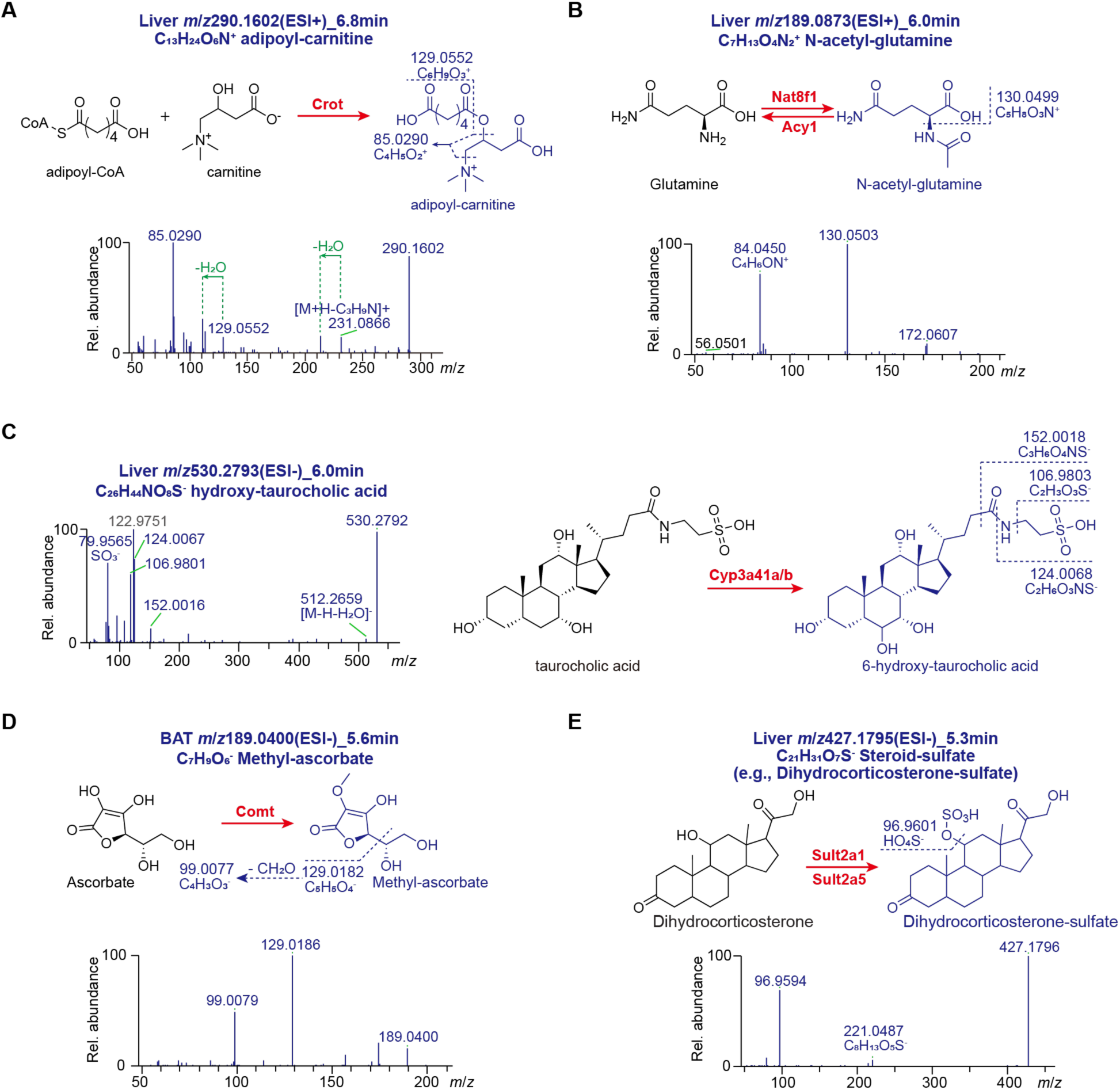
MS2 analyses supporting structure assignments of metabolite mass features in Figure 3**. (A)–(E)** Major fragmentation reactions and resulting fragment ions are indicated with MS2 spectra that were derived from pooled metabolite extracts. **(A)** is related to Figure 3F, **(B)** is related to Figure 3G, **(C)** is related to Figure 3I, **(D)** is related to Figure 3J, and **(E)** is related to Figure 3K.

**Figure S2.**
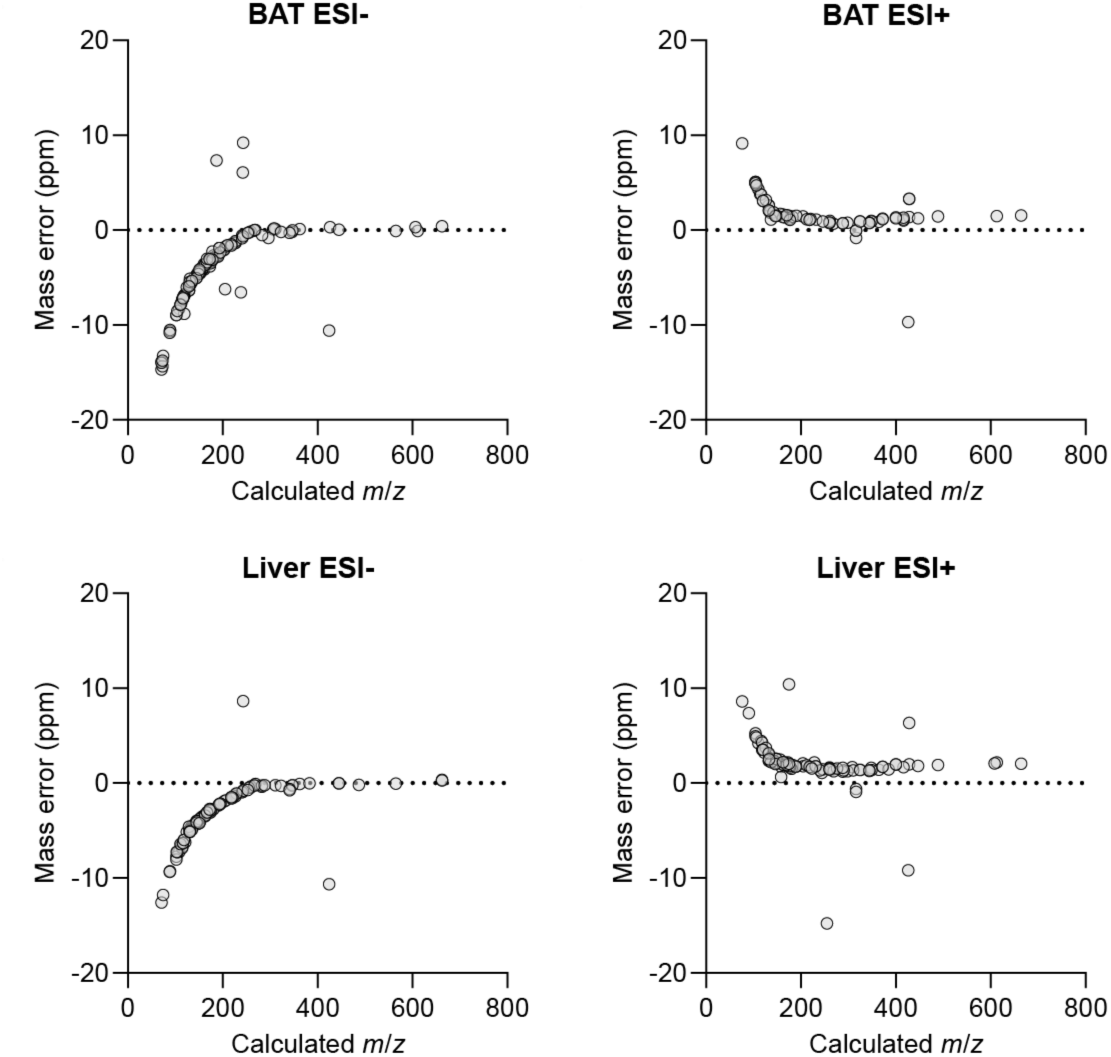
Mass accuracy of UnCLAMP feature detection across tissues and ionization modes. Mass error (ppm) between the calculated exact *m/z* of metabolites in MPCA panel and the observed *m/z* of their matched UnCLAMP mass features, plotted against calculated *m/z*, These distributions define the default tolerance of 10 ppm used for formula-based metabolite search in the web resource. Number of metabolites, BAT ESI- n=137, BAT ESI+ n=75, Liver ESI- n=108, Liver ESI+ n=98.

**Figure S3.**
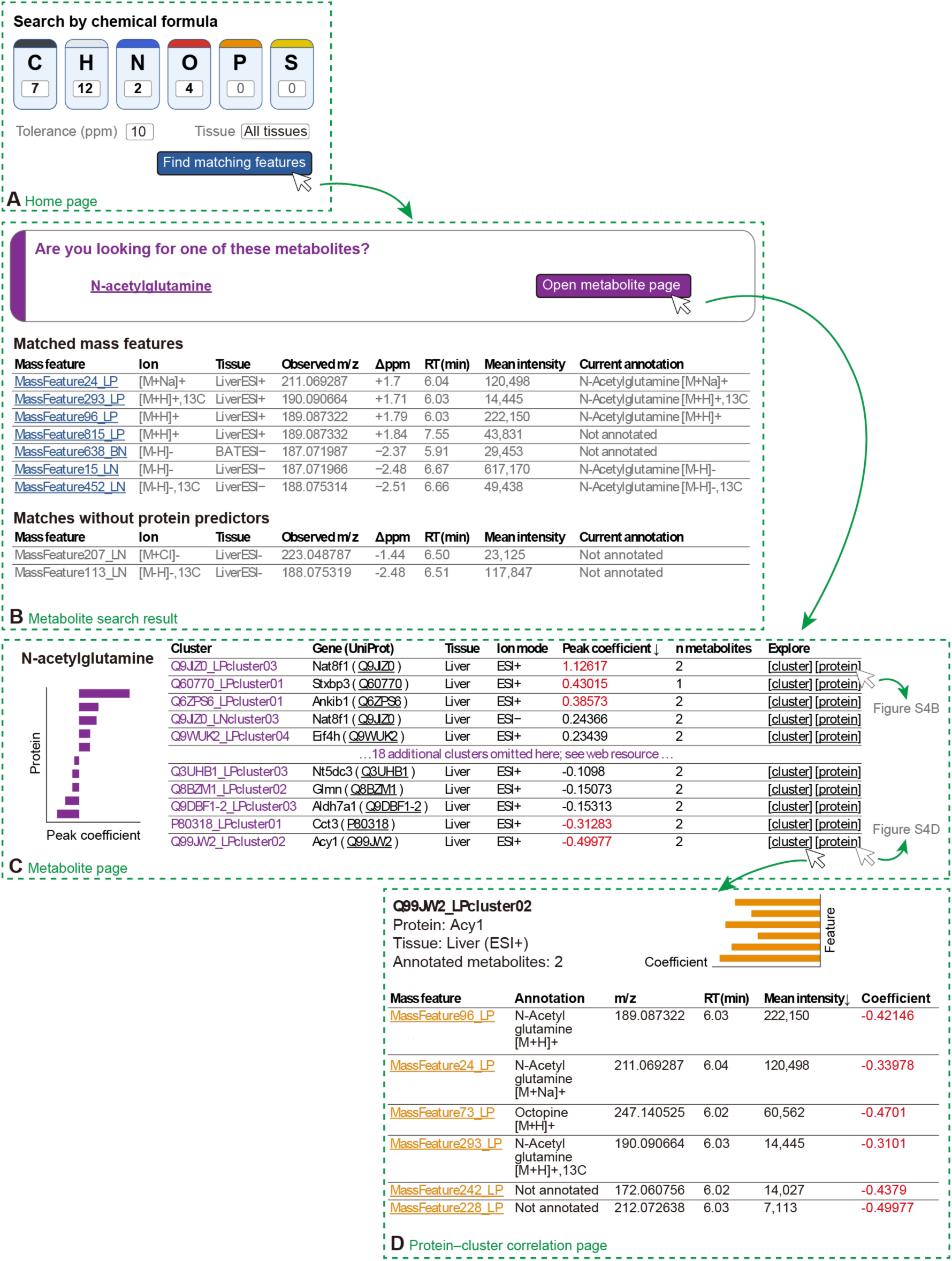
Navigation across the linked views of the UnCLAMP web resource, illustrated for N-acetylglutamine. The user enters an elemental composition with a chosen mass tolerance and tissue **(A)** and is returned annotated metabolites (if available) and the matched mass features **(B)**. The user can then examine the correlation clusters containing the metabolite of interest, ranked by peak coefficient **(C)**, and, for any chosen cluster, the individual mass features supporting it and their coefficients **(D)**.

**Figure S4.**
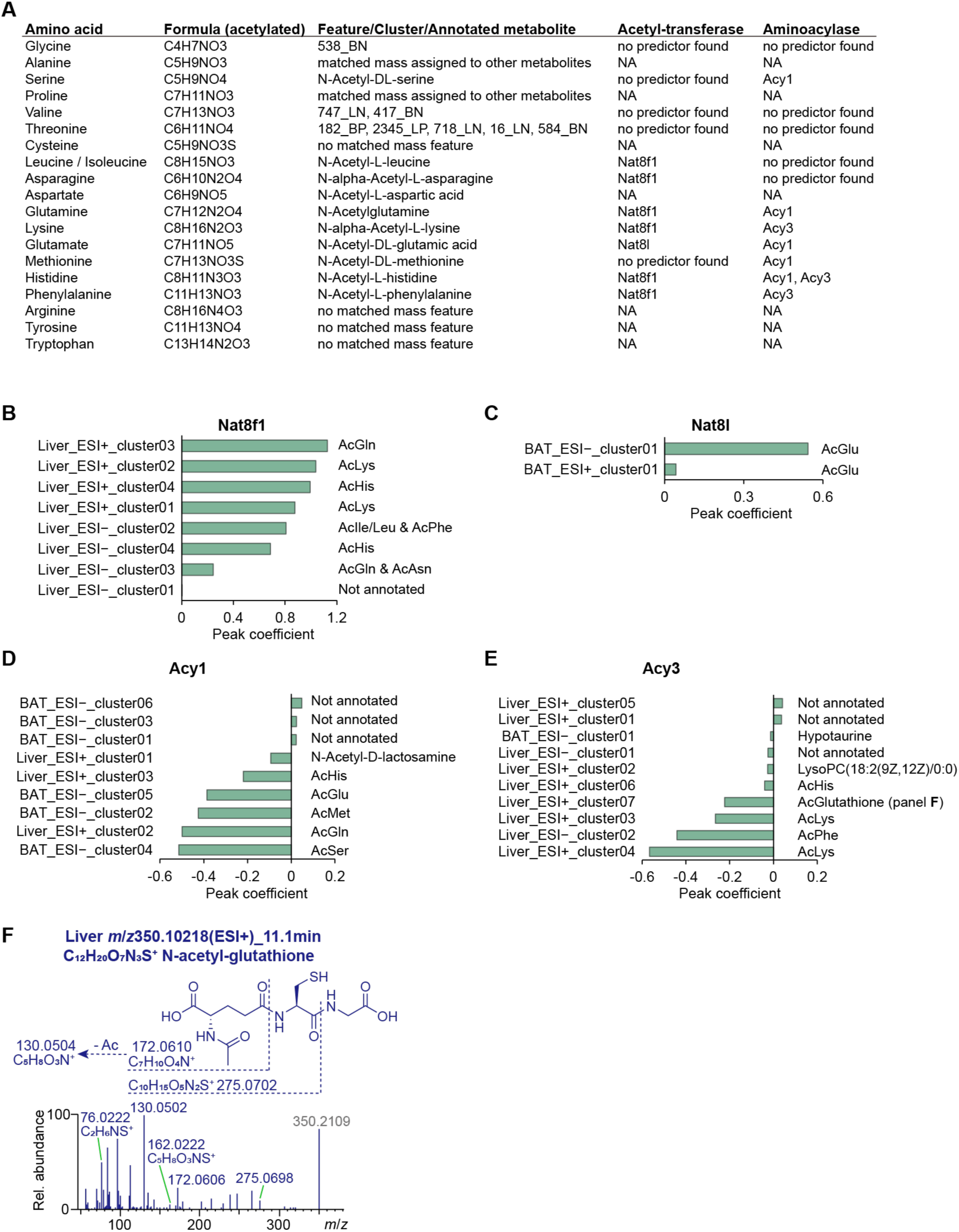
Web resource case study: acetylation–deacetylation enzymes of the acetylated amino acid class. **(A)** Results of querying all 19 acetylated proteinogenic amino acid formulas (leucine and isoleucine as one entry) through the workflow in **Figure S3**. NA, not applicable. **(B)–(E)** Correlation clusters associated with acetyltransferases **(B and C)** and deacetylases **(D and E)**, retrieved from the corresponding protein pages. **(F)** Structure and MS2 characterization of the unannotated Acy3-negatively-correlated feature from **E** assigned as N-acetyl-glutathione. Major fragmentation reactions and resulting fragment ions are indicated. MS2 spectrum derived from pooled metabolite extracts.

**Figure S5.**
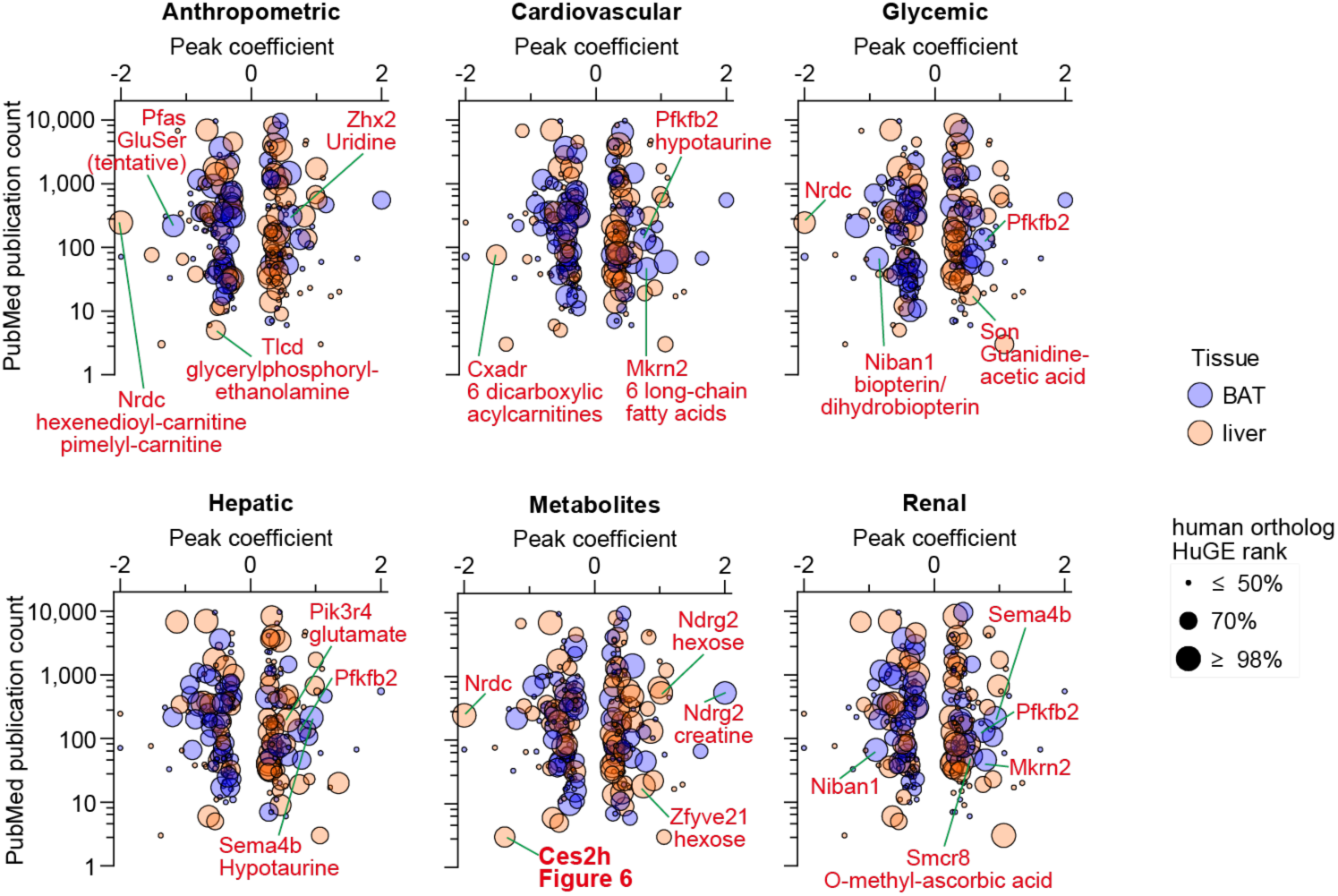
Human genetic evidence across six additional metabolic trait categories, related to Figure 5. Specific predictors displayed as in Figure 5E, with point size indicating the percentile rank of the summed HuGE score within each of six trait categories.

**Figure S6.**
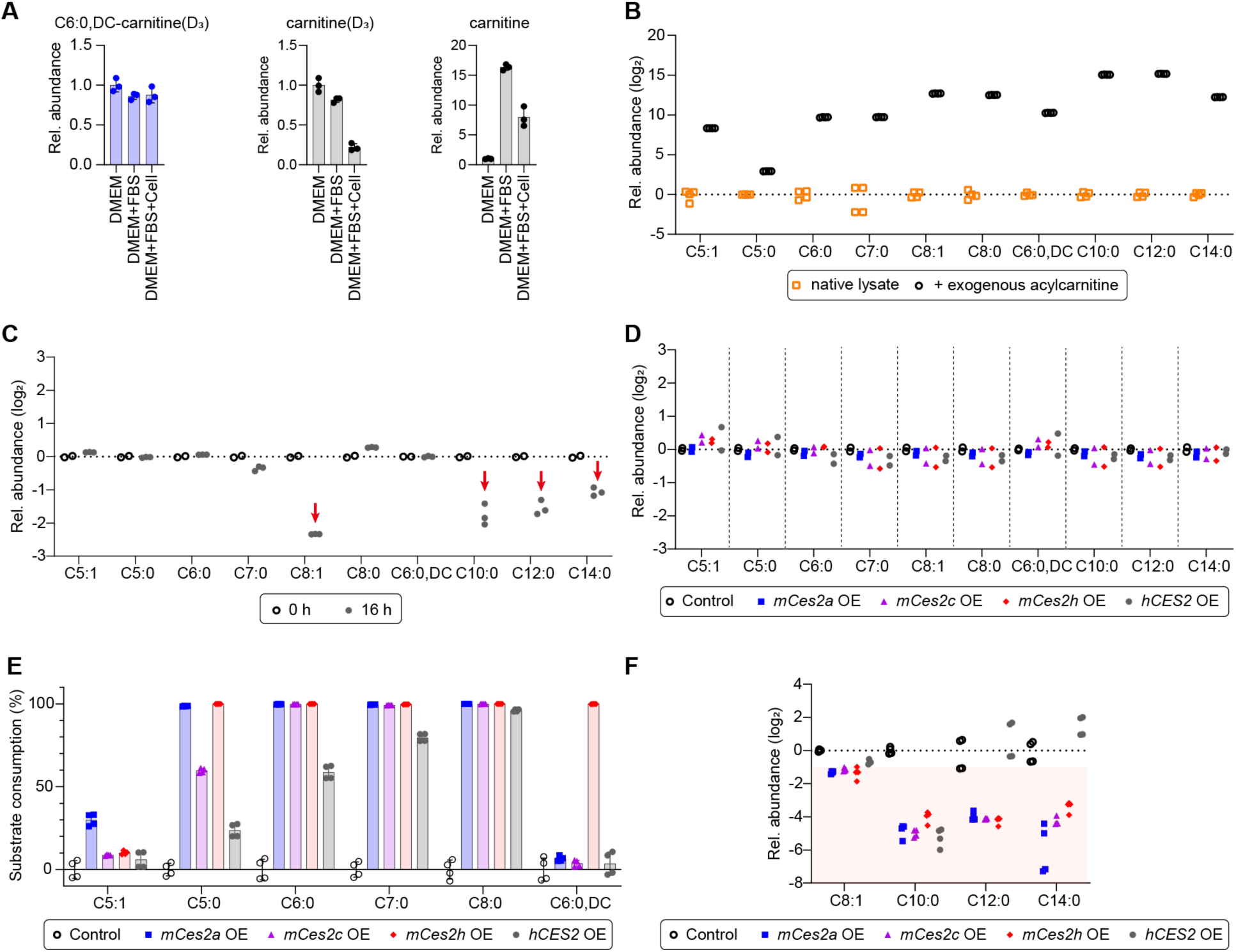
Substrate specificity of carboxylesterase-mediated acylcarnitine hydrolysis. **(A)** Relative abundance of the C6:0,DC-carnitine(D_3_) tracer, labeled free carnitine (D_3_), and total free carnitine after incubation in medium alone (DMEM), medium with serum (DMEM+FBS), or medium with serum and cells (DMEM+FBS+Cell). Number of biologically distinct samples, n=3. **(B)** Relative abundance of acylcarnitines in native cell lysates and in lysates supplied with exogenous chemical standards. Number of biologically distinct samples, n=4. **(C)** Endogenous acylcarnitine hydrolytic activity in control HEK293 cell lysate. Acylcarnitine standards were added to control lysate and quenched at 0 h or after 16 h at 37 °C. Red arrows mark species (C8:1, C10:0, C12:0, C14:0) that are significantly depleted by native lysate independently of CES overexpression. n=3 replicate reactions using lysates derived from biologically distinct samples. **(D)** Relative abundance of acylcarnitines in lysates from control, mCes2a-, mCes2c-, mCes2h-, and hCES2-overexpressing HEK293 cells supplied with exogenous acylcarnitine standards, quenched immediately with methanol (0 h). n=2 replicate reactions using lysates derived from biologically distinct samples. **(E)** Substrate consumption (%) of the acylcarnitine species not subject to endogenous hydrolysis. Same dataset as in Figure 7E. n=4 replicate reactions using lysates derived from biologically distinct samples. **(F)** Relative abundance of the acylcarnitine species subject to endogenous hydrolysis (identified in **C**) in lysates from control, mCes2a-, mCes2c-, mCes2h-, and hCES2-overexpressing HEK293 cells. n=4 replicate reactions using lysates derived from biologically distinct samples.

**Figure S7.**
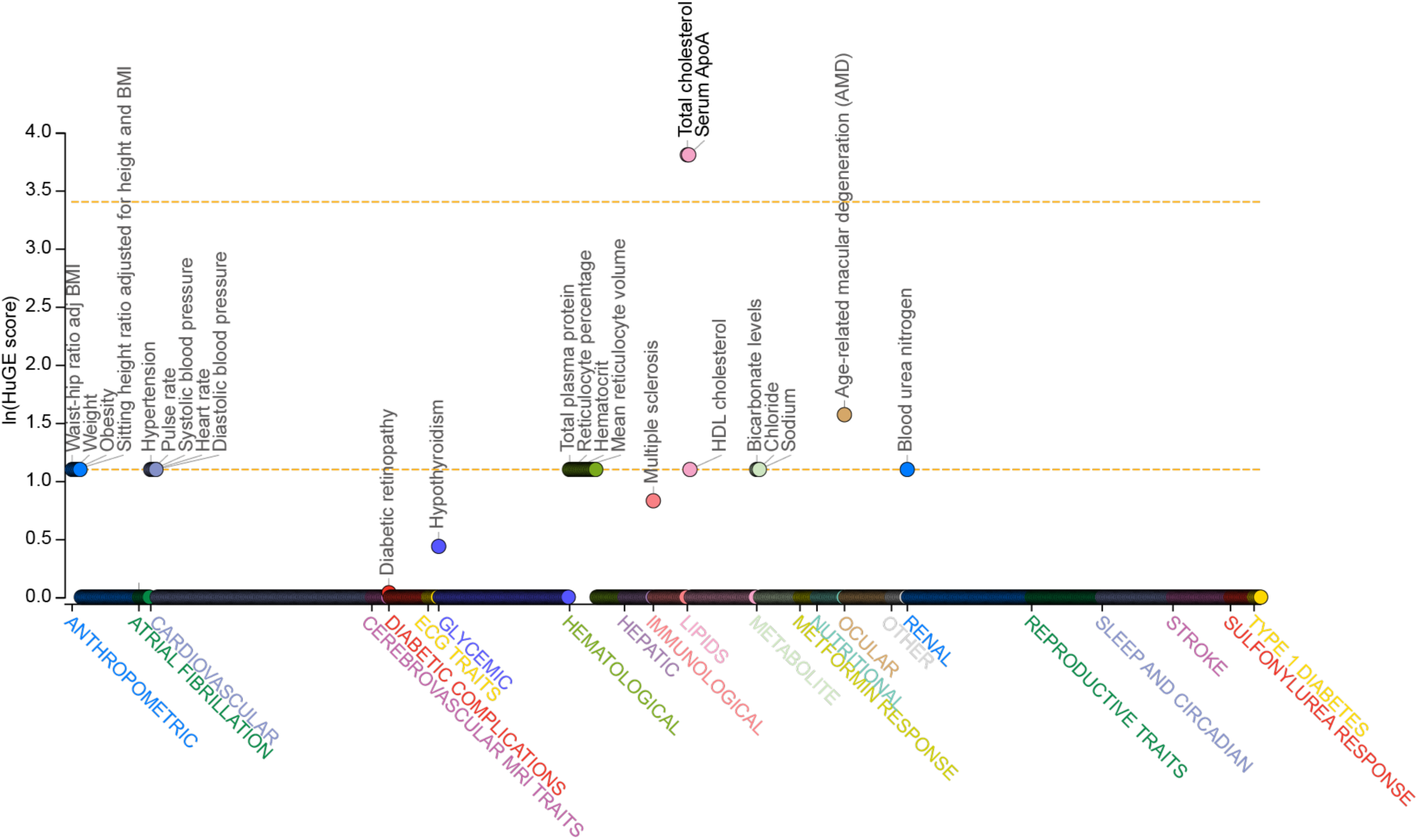
Human genetic evidence linking *CES2* to metabolic traits. HuGE (Human Genetic Evidence) scores for *CES2* across all traits catalogued in the Common Metabolic Diseases Knowledge Portal (https://hugeamp.org/). Each point is one trait; traits reaching at least the moderate-evidence threshold are labelled. Moderate evidence, lower line, HuGE = 3; very strong evidence, upper line, HuGE = 30.

**Figure S8.**
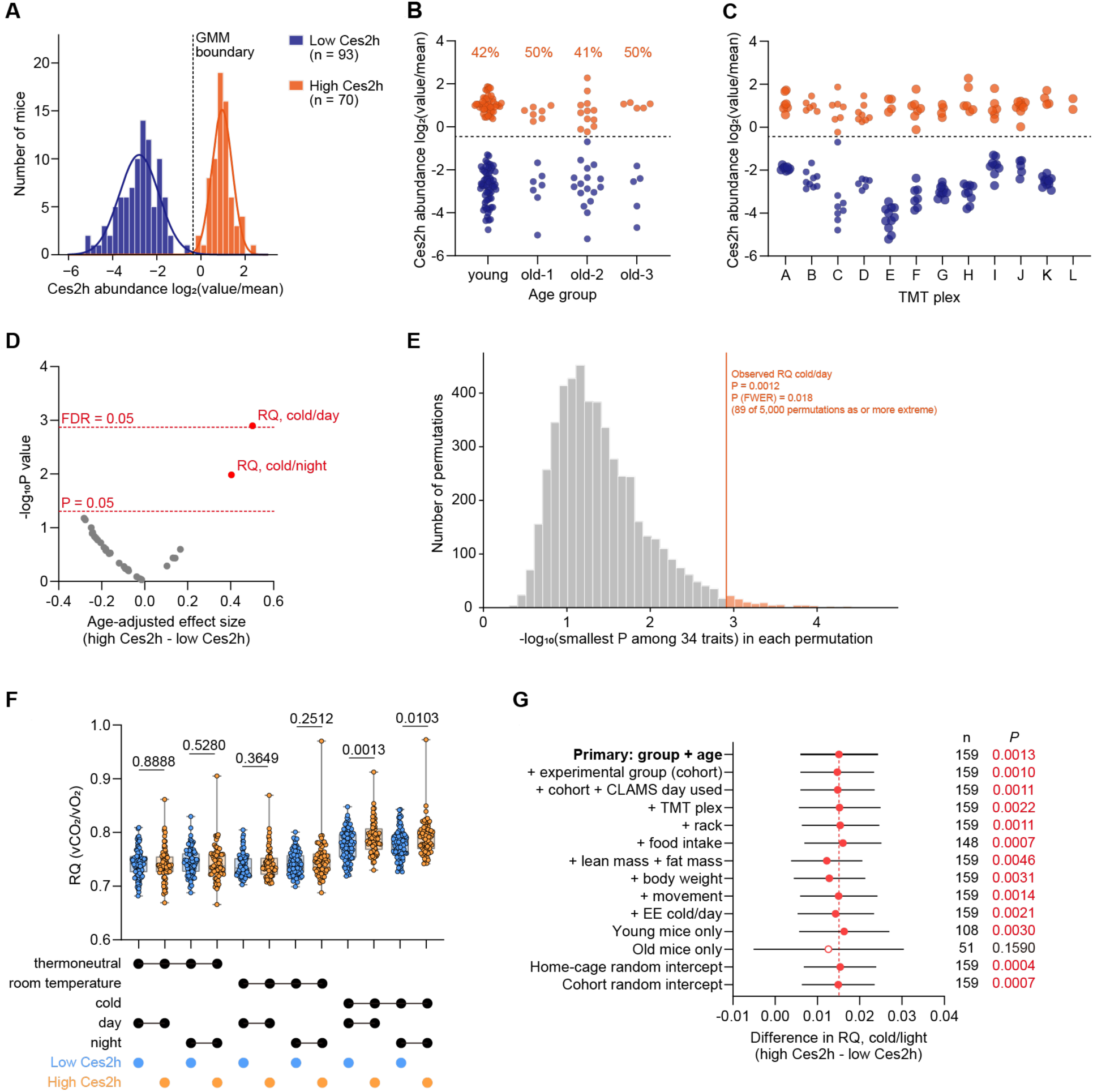
Hepatic Ces2h exists in two discrete abundance states in Diversity Outbred mice, and high-Ces2h mice show a cold-specific increase in respiratory quotient. **(A)** Distribution of liver Ces2h abundance across 163 mice. Curves show the components of a two-component Gaussian mixture model (GMM), and each mouse was assigned to the component with the higher posterior probability. A two-component model fits the data substantially better than one or three components; Bayesian information criterion 578.6 (2-component) vs 698.8 (1-component) and 589.3 (3-component). Number of mice in the two resulting groups: low Ces2h n=93, high Ces2h n=70. **(B)** Ces2h abundance by age group (young n=110, old-1 n=14, old-2 n=29, old-3 n=10). Percentages shown are the proportion of high-Ces2h mice in each group. **(C)** Ces2h abundance by TMT plex. n=14–15 mice in each plex except n=2 for plex L. The dashed line marks the GMM boundary in **B** and **C**. **(D)** Volcano plot of the association between Ces2h group and the 34 traits in Figure 7H. Each point is one trait. Effect size, *P* values, and FDR are calculated as Figure 7H. **(E)** Permutation test confirms that the cold RQ association is unlikely to arise by chance across 34 traits. Ces2h group labels were randomly permuted among mice within each age group 5,000 times. All 34 traits were tested (two-sided *t*-tests on age-adjusted, z-scored values), and the smallest *P* value was recorded. The histogram shows these 5,000 minimum *P* values. The orange line marks the observed *P* for cold light-phase RQ. **(F)** RQ in low-Ces2h and high-Ces2h mice under each temperature and light-phase condition. RQ was elevated in high-Ces2h mice only during cold exposure. Boxes show the median and interquartile range; whiskers extend from minimum to maximum; each point is one mouse. *P* values are from OLS regression adjusted for age (two-sided). Number of mice: Low Ces2h, n=90; high Ces2h, n=69. **(G)** Sensitivity analyses for the association between Ces2h group and cold light-phase RQ. Data are the estimated RQ difference between high- and low-Ces2h mice with 95% confidence intervals. The primary model was OLS regression of RQ on Ces2h group and age (Figure 7H). The following models added covariates to the primary model: experimental cohort, cohort plus CLAMS day, TMT plex, rack, food intake, lean and fat mass, body weight, locomotor activity, and cold light-phase EE. Additional rows (the bottom four rows) show the model fitted separately in young and old mice as well as linear mixed models with a random intercept for home cage or for cohort.

## SUPPLEMENTARY FILES

**Supplementary Table 1. protein and metabolite mass feature abundances and LASSO coefficients ST1A.** Protein abundances in BAT from 163 Diversity Outbred mice (LASSO proteomics input)

**ST1B.** Protein abundances in liver from 163 Diversity Outbred mice (LASSO proteomics input)

**ST1C.** Metabolite mass feature abundances in BAT (ESI-) from 163 Diversity Outbred mice (LASSO metabolomics input)

**ST1D.** Metabolite mass feature abundances in BAT (ESI+) from 163 Diversity Outbred mice (LASSO metabolomics input)

**ST1E.** Metabolite mass feature abundances in liver (ESI-) from 163 Diversity Outbred mice (LASSO metabolomics input)

**ST1F.** Metabolite mass feature abundances in liver (ESI+) from 163 Diversity Outbred mice (LASSO metabolomics input)

**ST1G.** BAT (ESI-) metabolite feature-protein correlation coefficient determined by LASSO model (LASSO output)

**ST1H.** BAT (ESI+) metabolite feature-protein correlation coefficient determined by LASSO model (LASSO output)

**ST1I.** Liver (ESI-) metabolite feature-protein correlation coefficient determined by LASSO model (LASSO output)

**ST1J.** Liver (ESI+) metabolite feature-protein correlation coefficient determined by LASSO model (LASSO output)

**Supplementary Table 2. Metabolite identifications**

**ST2A.** Compound groups matched to metabolite mass features, with predicted and HMDB molecular formulas.

**ST2B.** Metabolites identified in BAT (ESI-) across different evidence levels, with common adducts and isotopes annotated

**ST2C.** Metabolites identified in BAT (ESI+) across different evidence levels, with common adducts and isotopes annotated

**ST2D.** Metabolites identified in liver (ESI-) across different evidence levels, with common adducts and isotopes annotated

**ST2E.** Metabolites identified in liver (ESI+) across different evidence levels, with common adducts and isotopes annotated

**Supplementary Table 3. Protein-metabolite feature cluster correlations**

Protein_cluster format: [UniProt ID]_[Tissue, B-BAT, L-liver][ESI mode, N-negative, P-positive][cluster number]

**Supplementary Table 4. Integrating UnCLAMP with metabolite–protein cofolding for direct biochemical relationships**

208 testable protein-metabolite pairs for cofolding (see **Figure 3A** for list generation) and summary of AlphaFold 3 and Boltz-2 models

**Supplementary Table 5. Protein predictor specificity (as effective number of correlated clusters, N_eff, inverse Simpson index)**

**ST5A.** N_eff for all proteins with non-zero association with metabolites in BAT

**ST5B.** N_eff for all proteins with non-zero association with metabolites in liver

**Supplementary Table 6. Integrating UnCLAMP with publication history and human genetic evidence**

**ST6A.** Summed HuGE scores across seven metabolic trait categories in the Common Metabolic Diseases Knowledge Portal, for human orthologs of all 9,415 quantified proteins

**ST6B.** Correlation strength, publication history, and human genetic disease evidence for specific predictors of metabolites

**Supplementary Table 7. Molecular docking of acylcarnitines in mCes2h and hCES2 ST7A. Settings: receptor preparation, docking, and minimization**

**ST7B.** Catalytic geometry score (CGS)

**ST7C.** Cluster-level results

**ST7D.** Contact geometry

**Supplementary Table 8. Hepatic Ces2h abundance and metabolic trait associations ST8A. Liver Ces2h abundance and group assignments**

**ST8B.** Association of liver Ces2h abundance and 34 metabolic traits in Diversity Outbred cohort

**ST8C.** Permutation null distribution: smallest *P* value among 34 traits in each of 5,000 permutations

**Supplementary Data 1. All docking results (in PDB format) of adipoyl-carnitine–mCes2h and octanoyl-carnitine–hCES2 complexes**

